# A Conformationally Gated Hydrophobic Patch in HIV-1 Protease Flaps: Implications for Condensate-Like Assembly

**DOI:** 10.64898/2026.12.07.771957

**Authors:** Mandy E. Blackburn, Gail E. Fanucci

## Abstract

HIV-1 protease (HIV-1 PR) localizes within nucleocapsid–genomic RNA condensates during viral maturation, where it assembles and processes Gag and Gag-Pol via interactions within the condensates. By combining a structural survey of flap-tip hydrophobic exposure with residue-resolved ¹H–¹⁵N HSQC measurements, we define a candidate interface for condensate and protease-protease interactions. Specifically, we show that the hydrophobic surface area of the flap region (residues 43–58) increases from 411 Å² in the closed state to 850 Å² in the wide-open crystal state to 1049 Å² in a molecular dynamics-simulated open state. This exposure is driven mainly by Ile50 and Ile50′, whose contribution rises nearly eightfold, and is conformationally graded rather than static. HSQC spectra of subtype B HIV-1 PR (D25N) show that the three cosolutes examined act through distinct routes. Ficoll 400 uniformly attenuates resonance intensity with minimal residue-specific shifting, indicating excluded-volume effects. PEG 8000 produces the largest residue-dependent shifts and the most severe signal loss, with a flap-enriched shift component at low concentration, consistent with weak physical association at exposed hydrophobic residues. Sucrose produces small residue-dependent shifts with little resonance loss. Residue assignments also clarify earlier spin-labeling ambiguity at K55C, where cosolutes alter CW EPR lineshapes without changing DEER distances. We propose this hydrophobic patch as a candidate interface for protease partitioning into maturation condensates, with exposure governed by flap conformation.

## 1. Introduction

HIV-1 protease (HIV-1 PR) is a homodimeric aspartyl protease that cleaves the Gag and Gag-Pol polyproteins during virion maturation and is a principal target for antiretroviral therapy.[1,2] It functions via a pair of solvent-exposed, flexible β-hairpin flaps that gate access to the active site, making flap dynamics central to substrate recognition, inhibitor binding, and the emergence of drug resistance (Figure 1).[3,4] Mutations distant from the active site can alter flap conformational sampling without directly perturbing catalytic residues, making flap behavior mechanistically and clinically relevant across environments.[5–8]

**Figure 1.**
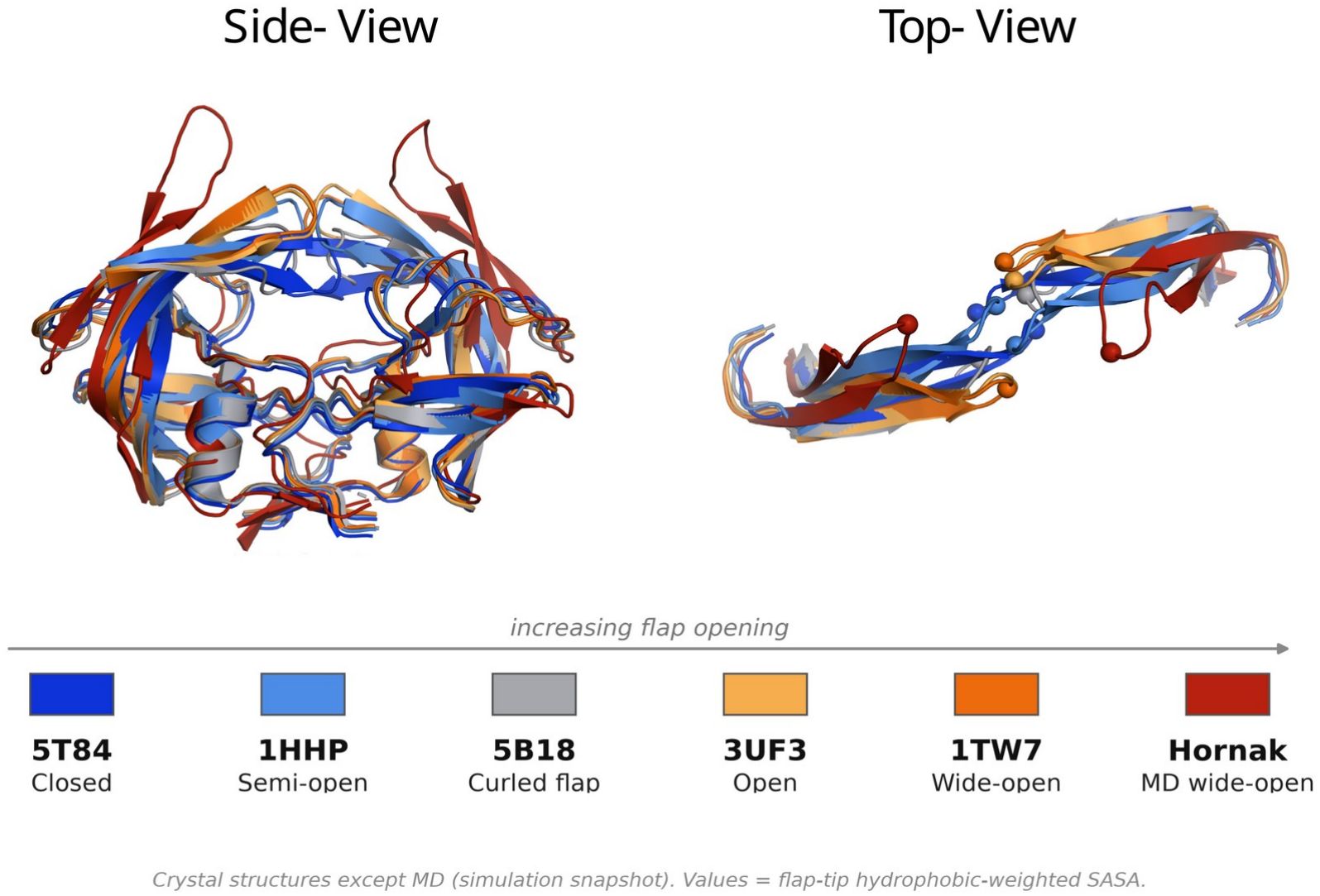
Ribbon overlays of HIV-1 PR crystal structures spanning the closed-to-wide-open flap continuum. Structures shown are closed subtype B (PDB 5T84, L63P); semi-open wild-type subtype B (PDB 1HHP); the curled-flap M46I/I47V/I50V/F53L/I54V/Q58E variant (PDB 5B18); the open PR20 clinical isolate (PDB 3UF3); and the wide-open MDR769 multidrug-resistant isolate (PDB 1TW7). We obtained coordinates from the Protein Data Bank; removed crystallographic waters, ions, and alternate conformers; and generated biological dimers by BIOMT expansion when the deposited asymmetric unit contains a single monomer, as for 1HHP. Structures were superposed on the core scaffold (residues 1–42 and 59–99 of both chains), with the flap region (residues 43–58) excluded from the fit so that flap differences are not distributed into the superposition; core RMSD values relative to the semi-open structure (1HHP) are 0.83–1.10 Å for the crystallographic structures. We include a sixth conformation, derived from an MD simulation of apo HIV-1 PR, for comparison; these coordinates are not deposited in the Protein Data Bank, were prepared identically to the crystallographic structures, and superpose with a core RMSD of 2.09 Å relative to the semi-open structure (1HHP). All dimers are shown in a common orientation with the flaps uppermost and the catalytic Asp25/Asp25′ dyad at the base.

HIV-1 PR operates in densely crowded, compositionally complex environments during assembly and maturation, where macromolecular crowders, osmolytes, and cryoprotectants can modulate protein behavior.[9,10] It remains unclear which solvent-exposed surfaces of the enzyme are most sensitive to different classes of cosolutes and how these interactions influence local dynamics without necessarily driving large backbone rearrangements.[11,12] The flap tips are a natural place to look. They present solvent-exposed hydrophobic residues implicated in flap motion, inhibitor response, and intermolecular contact, making this region a candidate interface for solute-dependent modulation of protease function and a potential contributor to interaction networks that could support condensate-like assembly in virion-relevant environments.

Structural and computational studies have identified hydrophobic clusters that contribute to protease stability, dimerization, and flap opening, including a network centered on Ile50 at the flap tip and nearby residues.[13,14] Structural work on flap opening has largely focused on the enclosed active-site cavity and its accessibility to inhibitors, with comparatively little attention given to the outward-facing flap surface that a cosolute would encounter.[1,2] We therefore begin by extending this structural context with a comparative solvent-accessibility analysis of the flap-tip patch across conformations spanning the closed-to-wide-open continuum, then turn to NMR to examine how the same surface behaves in solution under different crowding conditions.

¹H–¹⁵N HSQC chemical shift perturbation (CSP) analysis is well suited to this question because it separates globally distributed changes from slower molecular tumbling globally from localized perturbations arising from specific surface interactions.[11,15] Crowley and co-workers clearly demonstrated this distinction in a cosolute system, finding that PEG produces concentration-dependent chemical shift perturbations in cytochrome c that map onto the exposed hydrophobic surface surrounding the heme edge.[15] One loop resonance broadened beyond detection, while average line widths increased by only 25–35% at 200–300 g/L — far less than the bulk viscosity would predict. The perturbed surface coincided with the one cytochrome c uses for its physiological redox partners, and the effect was independent of PEG molecular weight from 3350 to 20,000 - indicating association with glycol segments rather than crowding by the intact polymer. The same protein embedded in agarose, a hydrophilic polysaccharide, gave essentially unchanged spectra. Those authors concluded that hydrophilic polysaccharides better satisfy the criterion of inertness and predicted that PEG association should scale with the magnitude of the hydrophobic surface a protein presents.

Work since has reinforced that crowding agents are not interchangeable and that few are strictly inert. Residue-level studies show that synthetic polymers combine excluded-volume stabilization with weak, site-specific binding to the folded state: for chymotrypsin inhibitor 2 in poly(vinylpyrrolidone), roughly 80% of residues showed volume exclusion, while about half also showed weak native-state interaction.[16] PEG has been shown to destabilize and affect other small proteins through chemical shift perturbations and selective broadening confined to defined residue subsets rather than distributed across the spectrum.[17] Comparative work makes the same point from the other direction: a protein crowder that engages a specific functional interface can measurably shift a binding equilibrium, whereas Ficoll-70 in the same system behaves as a volume-exclusion agent.[18] Together, these results shift the question from how much crowder is present to which surfaces a given cosolute contacts — a question that requires residue-level observables and a protein whose exposed surfaces are structurally defined. HIV-1 PR is well suited to that test because the surface most likely to report cosolute contact is also the one whose exposure varies with flap conformation.

More than fifteen years ago, this laboratory characterized HIV-1 PR’s flap-surface behavior under cosolute stress in detail.[12] Those experiments were more decisive about what the perturbation was not than about what it was. Site-directed spin labeling at K55C, examined with four nitroxide labels differing in tether length and attachment chemistry, showed that continuous wave electron paramagnetic resonance (CW EPR) lineshapes respond strongly and systematically to glycerol, sucrose, and poly(ethylene glycol), and only weakly to Ficoll 400, in an order that does not follow the viscosity ranking of the same series. Double electron-electron resonance (DEER) measurements on the same samples showed that mean interflap distances and distance distributions remain invariant within error between conditions of matched viscosity and mismatched osmolality, placing the effect outside the flap backbone. What remained was a change localized to the flap-tip environment that we could not assign: the available data could not distinguish altered hydration of the label itself from association of the cosolute with the adjacent protein surface, and we stated that ambiguity as an open question. We hypothesized, citing the cytochrome c work, that polyethers and glycerol interact nonspecifically with hydrophobic protein surfaces, but at the time we had no residue-level observable to test it.

What was missing was less a measurement than a framework. A weak, chemistry-selective association at a conformationally variable hydrophobic surface lacked a settled interpretive context when those experiments were performed.[36] The subsequent literature on biomolecular condensates and their precursor regimes supplies one:[10,19,20] a hydrophobic patch whose solvent exposure is gated by a conformational equilibrium constitutes a conditional adhesive element, and a cosolute series spanning excluded volume, osmotic pressure, and amphiphilic surface association directly tests which chemistries engage it. Residue-resolved NMR can now provide insights into a mechanism that evokes PR-PR interactions and co-solute surface interactions.

Here, we combine that structural survey with ¹H–¹⁵N HSQC measurements of subtype B HIV-1 PR (D25N) in the presence of Ficoll 400, PEG 8000, and sucrose. The structural analysis shows that the hydrophobic-weighted solvent-accessible surface area at the flap tips increases from 411 to 850 Å² across the crystallographic closed-to-wide-open series and further to 1049 Å² in a simulation-derived wide-open conformation, driven predominantly by Ile50 and Ile50′. In solution, the three cosolutes act through distinct routes: Ficoll 400 attenuates resonance intensity nearly uniformly, with minimal residue-specific shifting; PEG 8000 produces the largest residue-dependent shifts and the earliest loss of resonances, with a flap-enriched shift component at low concentration; and sucrose produces small residue-dependent shifts with little resonance loss. In this light, the earlier CW EPR and DEER results show that the flap-tip surface can be strongly perturbed while the mean interflap distance remains essentially unchanged, turning an apparent contradiction between the two spectroscopies into a consistent account in which local surface chemistry and backbone geometry are reported separately. We propose this conformationally gated hydrophobic patch as a candidate interface for protease partitioning into maturation condensates.

## 2. Results

### 2.1. The Flap-Region Hydrophobic Surface Is Conformationally Graded Across the HIV-1 PR Structural Landscape

Using solvent-accessible surface area weighted by Kyte–Doolittle hydrophobicity,[21] we compared the flap region (residues 43–58 of both monomers) across conformations spanning the closed-to-wide-open continuum: closed subtype B (PDB 5T84, L63P);[22] semi-open wild-type subtype B (PDB 1HHP);[23] a curled flap-tip conformation from a darunavir-resistant clinical variant (PDB 5B18);[24] the open PR20 clinical isolate (PDB 3UF3);[25] and the wide-open MDR769 multidrug-resistant isolate (PDB 1TW7),[26] along with two conformations extracted from molecular dynamics simulations of the apo enzyme (Figure 2 and Tables S1–S2).[3]

**Figure 2.**
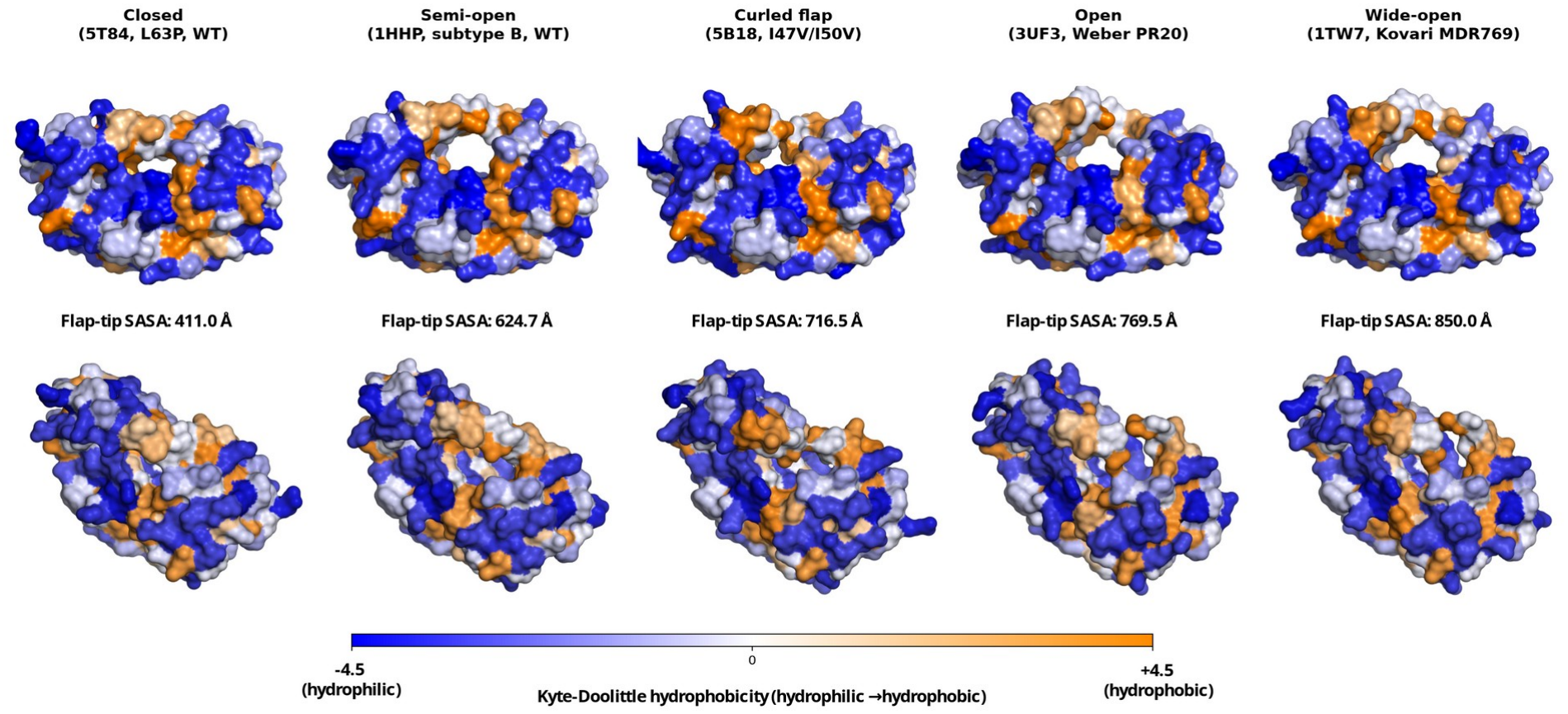
The flap-region hydrophobic patch of HIV-1 PR is conformationally graded across representative crystal structures. Structures are ordered by increasing flap opening: closed (5T84, L63P), semi-open (1HHP, WT), curled-flap (5B18, M46I/I47V/I50V/F53L/I54V/Q58E), open (3UF3, PR20), and wide-open (1TW7, MDR769). Each dimer is rendered in the top row with flaps up and in the bottom row as an angled top view, with the surface colored by Kyte-Doolittle hydrophobicity (colorbar, −4.5 to +4.5); the hydrophobic-weighted SASA (Å²) of the flap-region patch (residues 43–58, both chains) is indicated below each panel. Per-residue solvent-accessible surface area was calculated with Free SASA on the biological dimer, with crystallographic waters, ions, and alternate conformers removed, and weighted by each residue’s normalized Kyte-Doolittle hydrophobicity score (w = max(KD,0)/4.5), then summed over the flap region to yield the hydrophobic-weighted flap-region SASA reported for each structure.

We find that the hydrophobic-weighted solvent-accessible surface area (SASA) increases across the closed-to-wide-open crystallographic series, from 411 Å² in the closed structure to 850 Å² in the wide-open structure. The curled structures show that hydrophobic exposure is not determined by a single flap-opening coordinate (Table S1). We also evaluated simulation-derived curled and wide-open conformations using the same SASA and geometric analyses. Because they are not experimentally deposited structures, we do not include their rendered surfaces in the crystallographic series of Figure 2; instead, we show them in Figure S4. Nevertheless, the MD wide-open conformation yields the largest hydrophobic-weighted flap-region SASA in the set (1049 Å²), exceeding the crystallographic wide-open value of 850 Å² for 1TW7. By contrast, the MD curled conformation has an intermediate value of 668 Å², greater than the semi-open crystal structure (625 Å²) despite a shorter Lys55–Lys55′ separation of 21.6 Å.

The residue-50 pair contributes significantly to the increase in calculated hydrophobic exposure. Its weighted contribution is 46 Å² in closed 5T84 (55 Å² in the independent closed structure 3IXO), 194– 337 Å² in the nonclosed crystal structures, and 366 Å² in the simulated wide-open state (Figure S1; Tables S1A and S1B). Relative to 5T84, the simulated wide-open state exhibits an approximately eightfold increase at Ile50/Ile50′, compared with a 2.6-fold increase for the entire flap-region patch; the residue pair accounts for approximately half of the absolute increase between these endpoints. Notably, the darunavir-resistant curled structure departs from a simple opening coordinate. Its intramonomer Ile50→Asp25 Cα separation is 13.5 Å on average across the two chains, comparable to the closed structure (13.9 Å), yet its flap-region hydrophobic exposure is about 75% greater than that of the closed structure. This structure is also asymmetric between chains (14.9 and 12.0 Å), consistent with prior simulations in which one monomer curls persistently while the other does not. Patch exposure and flap opening are therefore related but not equivalent observables.

#### Flap-region hydrophobic exposure is governed by conformation rather than sequence

Several structures in the series above are drug-pressure-selected variants that carry substitutions within residues 43–58, so the increase in exposure could in principle reflect sequence rather than conformation. To separate these contributions, we extended the comparison to ten apo crystal structures, five from untreated sequences and five from drug-pressure-selected variants, restricting the set to ligand-free entries because inhibitor binding itself drives flap closure (Table S1). Reproducibility was estimated from the two crystallographically independent dimers in the asymmetric unit of PDB 5KR2[8], which differ by 24.6 Å² (about 6%); differences below approximately 25 Å² were treated as not interpretable.

The PI-naive structures provide a natural sequence control. Residues 43–58 are identical across subtypes A, B, and C except at position 57, where the subtype A structure carries Lys in place of Arg; neither residue carries hydrophobic weight, so the flap-region composition entering the metric is the same in all five. Natural polymorphism in these structures lies instead at the hinge, cantilever, elbow, and dimer interface. At this fixed flap composition, hydrophobic-weighted exposure still spans 409 to 782 Å² among the crystal structures, from closed (3IXO, 409 Å²; 5T84, 411 Å²) through semi-open (1HHP, 625 Å²) to open (subtype C 3U71, 776 Å²; 2R8N, 782 Å²), and reaches 1049 Å² in the simulated wide-open conformation.[22,23,27–29] Conformation alone therefore produces a 2.6-fold range in exposure without changing the residues that make up the patch.

When conformation is matched, drug-pressure selection has no group-level effect. Restricting the comparison to open apo structures (Lys55–Lys55′ > 25 Å), the three untreated structures have a median exposure of 776 Å² (range 625–782 Å²), and the five drug-pressure-selected structures have a median of 777 Å² (range 720–1049 Å²), a difference of 0.9 Å² relative to the 25 Å² reproducibility limit. Four structures, 3UF3, 3U71, 4NPU, and 2R8N, fall within 13 Å² of one another despite mixing untreated and drug-pressure-selected sequences.[25,28–30] The apparent difference across the full set, a median of 625 Å² for untreated versus 777 Å² for drug-pressure-selected structures, arises because two of the five untreated structures are closed (3IXO and 5T84), whereas none of the drug-pressure-selected structures are. Both closed forms agree with solution DEER measurements of the corresponding constructs: the L63P single mutant adopts a predominantly closed-like conformational ensemble,[31] and a closed subpopulation has been reported for P81S, the substitution carried by 3IXO. Thus, the closed crystal forms reflect the solution ensemble rather than a crystallization artifact.

One structure departs from this pattern because of composition rather than conformation. PR-S17 (5T2E)[32] reaches 1049 Å², 267 Å² above the untreated open range, at a Lys55–Lys55′ separation of only 29.3 Å. It is the only structure in the set with seven hydrophobically weighted flap-tip contributors rather than six, because G48V replaces a glycine that carries no weight with a valine that carries nearly a full unit. The darunavir-resistant 5B18 is sensitive to the choice of hydrophobicity scale: it lies above wild type on the Kyte–Doolittle scale (720 Å²) but below it on the Wimley–White scale[33] (556 Å²) and on scale-free apolar surface area, because its valine-rich flap tip is weighted differently by the two scales. Across the full set, however, rank order is preserved between scales (r = 0.92 between Kyte–Doolittle and Wimley–White; Supporting Information). Together, these comparisons show that the flap conformational ensemble sets exposure of the flap-tip hydrophobic surface, and that sites outside the patch tune this ensemble: the cantilever (L63P), the substrate-pocket wall (P81S), and the subtype background. Drug-pressure substitutions within the flap tip are one route to an open, exposed flap among several, not a privileged one.

### 2.2. Three Flap-Opening Geometries Order the Same Structures Differently

Because flap opening admits several geometric conventions, we measured three Cα–Cα distances on the same core-superposed coordinate set (Table S1). The intramonomer Ile50→Asp25 distance, conventionally used to gauge flap displacement relative to the catalytic core, increases from 13.9 Å in the closed structure (5T84) to 17.2 Å in the semi-open structure (1HHP) and to 18.8 Å in both the open (3UF3) and wide-open (1TW7) structures. The inter-tip Ile50–Ile50′ separation increases from 6.1 to 12.3 Å across the same series, but does not order the closed and semi-open structures: it is smaller in the semi-open structure (4.3 Å) than in the closed structure (6.1 Å). The interflap Lys55–Lys55′ distance, corresponding to the position interrogated by DEER in this system,[34,35] increases by 4.7 Å between the closed and semi-open structures (22.4 to 27.1 Å) and then varies by less than 0.5 Å across the curled, open, and wide-open crystal structures (28.3, 28.8, and 28.6 Å). Figure 3 plots these variables against one another.

**Figure 3.**
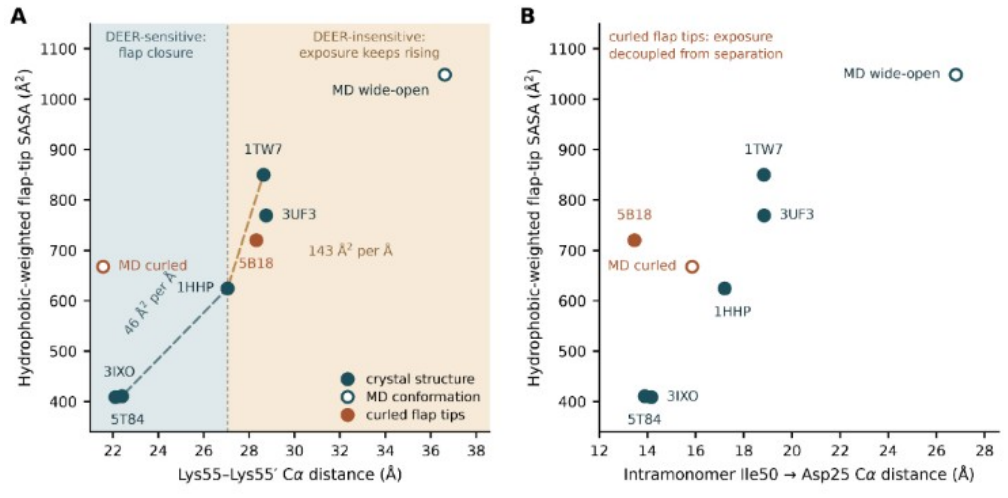
Flap-region hydrophobic exposure and flap-opening distances reveal distinct features of the HIV-1 protease conformational landscape. Hydrophobic-weighted solvent-accessible surface area (SASA) of the flap region (residues 43–58 of both protomers) is plotted against two Cα–Cα geometric measures for five inhibitor-free crystal structures (filled circles) and two conformations extracted from molecular-dynamics simulations of apo HIV-1 protease (open circles). (A) SASA versus interflap Lys55–Lys55′ separation. Dashed guides connect the closed and semi-open crystal structures and illustrate that this distance reports the closed-to-semi-open transition; above the semi-open state, flap-region exposure continues to increase while Lys55–Lys55′ changes little among the curled, open, and wide-open crystal structures. (B) SASA versus intramonomer Ile50→Asp25 separation. The curled crystal structure 5B18 and the simulation-derived curled conformation show that flap-region exposure can be elevated despite comparatively short Ile50→Asp25 distances. Thus, no single geometric measure uniquely reports flap-region hydrophobic exposure. Filled teal circles, crystal structures with Ile50; filled brown circle, 5B18, which carries M46I/I47V/I50V/F53L/I54V/Q58E; open circles, simulation-derived conformations. Values are given in Table S1.

This results in a difference in sensitivity rather than direction. Over the closed-to-semi-open interval, hydrophobic-weighted SASA changes by approximately 46 Å² per Å of Lys55–Lys55′ displacement. Above the semi-open state, the corresponding value is approximately 143 Å² per Å because SASA continues to rise even as Lys55–Lys55′ remains nearly invariant. The simulation-derived curled conformation makes this distinction especially clear: its Lys55–Lys55′ separation (21.6 Å) is shorter than that of the closed crystal structure, whereas its flap-region exposure (668 Å²) exceeds the semi-open value. Interflap distance and flap-region hydrophobic exposure therefore report on different segments of the flap conformational coordinate. This geometry imposes an important limitation on interpreting distance measurements at position 55. Lys55–Lys55′ is well positioned to distinguish the closed-to-semi-open transition but is comparatively insensitive to further opening beyond the semi-open state. Conversely, hydrophobic exposure continues to increase in that regime. Thus, a DEER result centered on K55–K55′ can report substantial flap closure while underreporting differences in opening extent that alter the exposed flap-region surface.

### 2.3. Hydrophilic and Amphiphilic Cosolutes Produce Distinct HSQC Responses

These previously unpublished cosolute titrations, described only in the doctoral dissertation of M. E. Blackburn,[36] were originally acquired to determine whether the pronounced flap-site CW EPR responses observed previously reflected bulk solution properties or changes in the local protease environment; we revisit and analyze them here in light of the structural analysis identifying the flap region as a conformation-dependent hydrophobic surface (Figure 4 and Figures S4). Chemical shift and resonance intensity report different mechanisms. A cosolute that acts only through excluded volume and viscosity should broaden resonances without shifting them,[9,11] and rigid sites should be affected more than flexible ones.[37] A cosolute that associates with the protein surface, even weakly, is expected to add residue-specific shifts at the contact surface,[15] and, depending on exchange conditions, selective broadening.[15,17]

**Figure 4.**
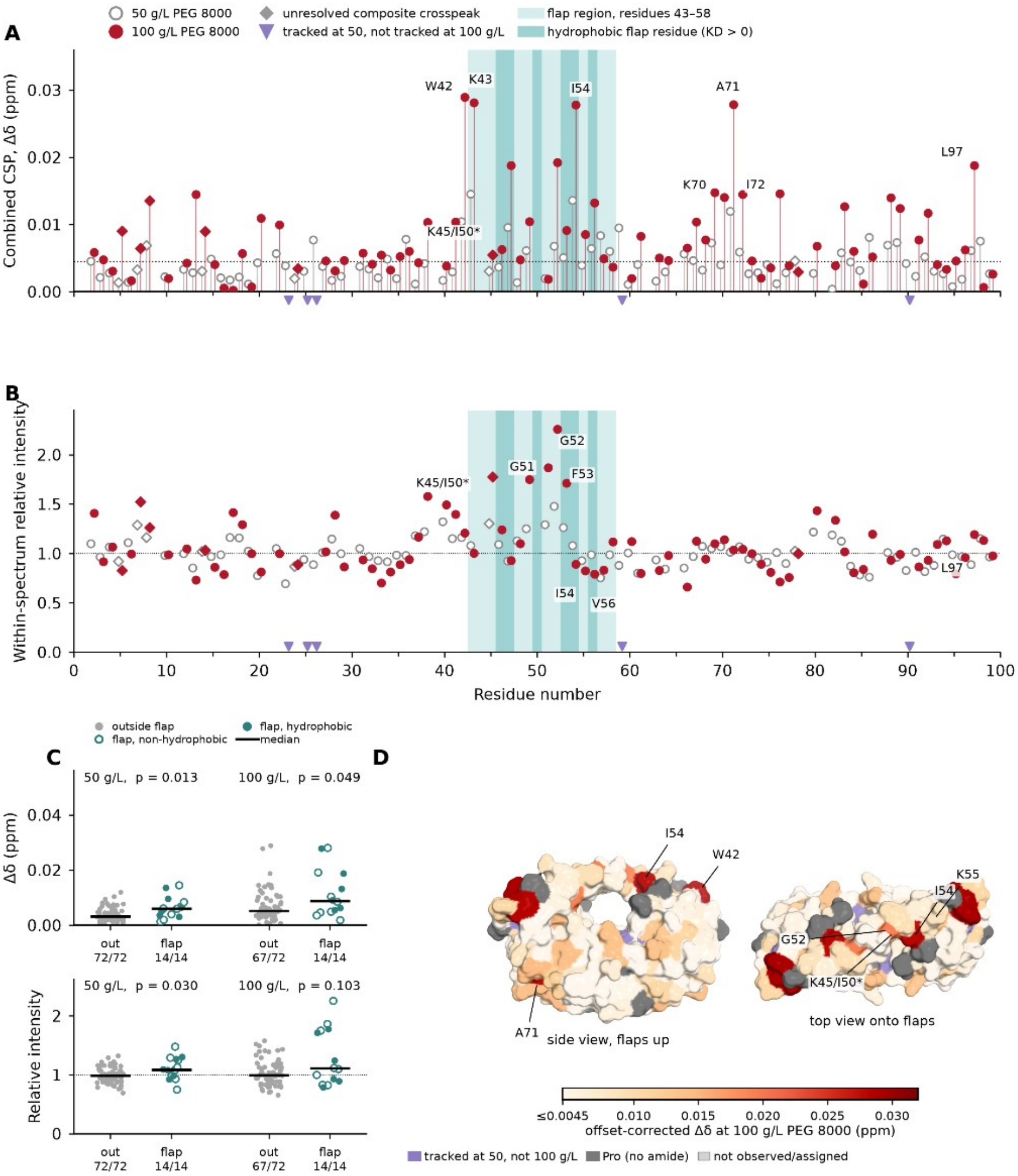
Residue-resolved PEG 8000 responses of HIV-1 PR D25N from the HSQC titration. (A) Combined amide chemical-shift perturbations (Δδ) at 50 and 100 g/L PEG 8000 after subtraction of the uniform per-spectrum offset, versus residue number. (B) Within-spectrum relative intensity at 50 and 100 g/L PEG 8000; a value of 1.0 corresponds to the median tracked feature of that spectrum. (C) Flap-region (residues 43–58) versus outside-flap distributions of Δδ (top) and relative intensity (bottom) at 50 and 100 g/L; horizontal bars are medians and p-values are two-sided Mann–Whitney tests (descriptive). (D) The inhibitor-free HIV-1 PR structure (PDB 1HHP) colored by offset-corrected Δδ at 100 g/L PEG 8000, in side (flaps up) and top views. Purple, resonances tracked at 50 but not 100 g/L; grey, not observed or assigned; darker grey, prolines. Unresolved composite crosspeaks are shown as diamonds and were each counted once. The dashed line in (A) marks one digital point (0.0045 ppm) in the ¹H dimension.

We therefore evaluated shift and intensity separately for each cosolute. Specifically, we collected ¹H– ¹⁵N HSQC spectra of subtype B D25N HIV-1 PR titrated with Ficoll 400 and PEG 8000 to 300 g/L in 50 g/L increments, and with sucrose to 250 g/L in 50 g/L increments (Figures S2 and S3). At the highest concentrations of the two polymers, the backbone amide region was no longer usable: the 300 g/L PEG 8000 spectrum, like its 250 g/L counterpart, retained no trackable backbone amide resonances, and the 300 g/L Ficoll 400 spectrum retained only 4 of the 86 reference features. At 150 g/L, Ficoll 400 and sucrose retained broadly interpretable amide spectra, whereas PEG 8000 produced extensive attenuation and loss of trackable resonances. We therefore used 150 g/L for qualitative cross-cosolute comparison of overall spectral behavior, but based residue-level PEG CSP and intensity analyses primarily on the 50 and 100 g/L spectra, where peak tracking remained substantially more complete. Comparing equal weight concentrations means the three cosolutes are present at very different molar concentrations: 150 g/L corresponds to 438 mM sucrose, 18.75 mM PEG 8000 chains (3.4 M ethylene oxide segments), and approximately 0.375 mM Ficoll 400 particles. Thus, sucrose exceeds Ficoll 400 in particle number by more than three orders of magnitude; particle concentration, polymer architecture, and local chemical interactions are not independently controlled in this comparison.

Spectral responses varied with solute identity. Of the 86 resolved reference features, Ficoll 400 retained 85, 86, 80, 48, 12, and 4 trackable features at 50 through 300 g/L, attenuating peak intensities broadly with little change in peak position. Sucrose retained 83, 86, 85, 85, and 75 features at 50 through 250 g/L, with small residue-dependent shifts and modest attenuation. PEG 8000 produced the strongest, concentration-dependent response, shifting and attenuating together: 86, 81, 28, 10, and 0 features remained trackable at 50-250 g/L. At 150 g/L PEG 8000, the retained resonances were predominantly the most intense peaks in the reference spectrum. These observations indicate that solute identity, rather than mass concentration alone, shapes the HSQC response of HIV-1 PR.

The three cosolutes differ simultaneously in molecular architecture, particle concentration, repeat-unit concentration, viscosity, osmolality, and polymer-overlap regime (Table 1). At 150 g/L, sucrose is approximately 438 mM; PEG 8000 is approximately 18.75 mM polymer chains but 3.4 M ethylene oxide segments; and Ficoll 400 is approximately 0.375 mM particles. These variables are not independently controlled in this comparison. Nevertheless, equal mass concentration does not produce equivalent spectral behavior. Ficoll 400 causes substantial global attenuation with minimal peak displacement, whereas PEG 8000 produces stronger concentration-dependent loss of trackability and heterogeneous CSPs among retained resonances. Sucrose produces a third, more modest response. Thus, the three additives are not spectroscopically interchangeable in this protein system.

**Table 1.** Physical properties of the three cosolutes at the concentration-matched analysis point of 150 g/L, with the observed ¹H–¹⁵N HSQC signature. The orderings of viscosity, osmotic contribution, and particle concentration are mutually inconsistent, and none of them predicts which residues shift.

| **Property** | **Sucrose** | **PEG 8000** | **Ficoll 400** |
|---|---|---|---|
| Architecture | disaccharide | linear polyether | sucrose–epichlorohydrin cross-linked copolymer |
| Nominal MW (Da) | 342 | 8 000 | 400 000 |
| Particle concentration at 150 g/L (mM) | 438 | 18.8 | 0.375 |
| Repeat-unit concentration at 150 g/L (mM) | 438 (sugar) | 3 405 (ethylene oxide) | not well defined (cross-linked) |
| Kinematic viscosity at 150 g/L, ~20–24 °C (cSt) | ≈1.3 | ≈14.5 | ≈9.5 |
| Osmolality (mOsm/kg) | ≈440 | not measured; ≤ ~40 expected from chain molarity | ≈80, indistinguishable from buffer |
| Overlap concentration c* (g/L) | not applicable | ≈60 | ≈160–450 |
| Physical regime at 150 g/L | concentrated cosolvent | semidilute, entangled | at or below overlap |
| HSQC intensity attenuation | modest | strong, with relatively retained flap-tip intensity | strong, and spectrally uniform |
| HSQC chemical shift perturbation | small, residue-dependent; no flap enrichment | largest of the series; flap-enriched at 50–100 g/L | minimal, no site selectivity |
| Trackable features (of 86) across the series | 83→75 (50–250 g/L) | 86→0 (50–250 g/L) | 85→4 (50–300 g/L) |
| Mechanistic assignment | weak, largely nonselective perturbation of the amide environment | weak amphiphilic association with exposed hydrophobic surface | excluded volume and increased τc |

Sucrose and Ficoll 400 viscosities are interpolated and extrapolated, respectively, from kinematic viscosities measured at 24 °C for this cosolute series; PEG 8000 viscosity is calculated from the published three-parameter correlation for aqueous PEG 8000 at 293 K. Sucrose osmolality is interpolated from vapor-pressure osmometry of the same series; the Ficoll 400 value is flat from 30 to 90 g/L and equal to buffer within error.

### 2.4. PEG 8000, and More Weakly Sucrose, Perturb a Solvent-Exposed Hydrophobic Surface at the Flap Tips

To distinguish residue-specific PEG responses from the spectrum-wide attenuation observed at high PEG concentration, we quantified combined amide chemical-shift perturbations and normalized peak intensities for each resonance that remained trackable across the PEG titration series. Table S5 reports per-resonance PEG chemical-shift changes, normalized intensities, tracking status, and assignment annotations; Figures S2 and S3 show the corresponding titration series. Of the 86 reference features tabulated in the PEG analysis, 86 remained trackable at 50 g/L, 81 at 100 g/L, and 28 at 150 g/L. Accordingly, we evaluated residue-level localization primarily at 50 and 100 g/L PEG 8000.

For this analysis, we defined the flap region a priori as residues 43–58, matching the structural window used for hydrophobic-weighted SASA calculations. The K45/I50 feature was treated as one composite flap crosspeak because the two resonances are unresolved under these conditions. We included it once in quantitative CSP, intensity, and tracking analyses; we cannot uniquely assign its behavior to either K45 or I50. Nevertheless, this shared feature documents coverage of both positions in the structural flap window. At 50 and 100 g/L PEG 8000, the trackable data identify a flap-proximal component of the PEG response. At 100 g/L, several flap-region resonances show measurable CSPs and/or attenuation. I54 provides the strongest resolved response among the hydrophobic flap-tip residues, with an offset-corrected combined CSP of 0.028 ppm and a within-spectrum relative intensity of 0.89. K43, the K45/I50 composite feature, G48, F53, and V56 also show measurable CSPs and/or attenuation. The full flap region contains 14 observed cross-peaks in the reference table; 14 remained trackable at 50 g/L, 14 at 100 g/L, and 7 at 150 g/L.

PEG-induced CSPs are not confined to the flap region. Several non-flap resonances, including W42, K70, A71, I72, and L97, show CSPs comparable to or larger than those at the flap at 100 g/L. The observed pattern is therefore best described as a multisite PEG response with a flap-proximal component, rather than as an exclusively flap-localized perturbation. At 150 g/L, severe loss of peak trackability prevents construction of a complete residue-level map and precludes assignment of missing features specifically to exchange broadening or direct PEG association.

Two of the largest PEG-induced perturbations, at A71 and L97, lie outside the flap region, in the cantilever (residues 59–75) and at the N/C-terminal dimer interface, respectively. Across ten crystallographic structures and two simulation-derived conformers, the backbone nitrogens at positions 71 and 97 have calculated SASA below 1 Å². Position-97 side-chain exposure remains approximately 0–6 Å², whereas position-71 side-chain exposure ranges from 2 to 24 Å². The neighboring side chains at positions 70 and 72 remain substantially exposed, with calculated areas of 123–176 and 69–111 Å², respectively (Table S8A). However, the side chain locations differ: L97 is buried in every structure (< 6 Å²), while the small A71 methyl side chain is partially exposed in some structures (2–24 Å²), with the greatest exposure in the wide-open and drug-pressure structures.

The A71 Cα also moves by only 0.7 and 1.6 Å relative to the semi-open structure in the closed and simulated wide-open conformations, whereas the flap tips move 3.8 and 6.8 Å. These observations argue against persistent direct contact at either amide and favor perturbations transmitted from neighboring surfaces. A71 is flanked by two strongly solvent-exposed cantilever residues, K70 and I72, whose side chains present 136 Å² and 89 Å² in the semi-open structure and remain exposed in every structure examined (124–176 Å² and 69–111 Å²). K70 and I72 are themselves among the largest non-flap perturbations (offset-corrected Δδ = 0.014 and 0.015 ppm at 100 g/L). The proximity of the buried A71 amide to the exposed, PEG-responsive K70/I72 region is consistent with an indirect perturbation transmitted through the cantilever, although the present data do not establish the initial site of PEG interaction. This region is mechanistically relevant: A71V and L63P are cantilever substitutions that bias the protease toward closed-like conformations through contacts with the hydrophobic core [7,38], so a crowder-sensitive cantilever surface lies on a known conformational-gating pathway.

L97 is distinct. It is fully buried in all twelve structures (side-chain SASA < 6 Å²), contacting Ile3′, Leu5′, Leu24′, Thr96′ and Leu97′ of the opposite protomer. It is an established energetic hot spot for dimerization.[39–41] At 100 g/L PEG, L97 combines a CSP in the 91st percentile (offset-corrected 0.019 ppm), whereas its β-sheet partners I3, T4 and F99 shift minimally. This localized combination is consistent with a crowding-sensitive perturbation of the dimer interface, for example, altered monomer–dimer exchange or repacking of the termini sheet. These structural interpretations carry an important limitation. Chemical shifts report a population-weighted average over all rapidly interconverting substates, so burial in deposited structures does not exclude transient solvent or cosolute exposure in sparsely populated conformers. It also does not exclude perturbations propagated through local-environment repacking without direct contact. We are not aware of published molecular dynamics analyses that report per-residue solvent accessibility for positions 71 or 97 along a flap-opening coordinate. Existing simulations report only that hydrophobic-core residues, including L97, retain limited solvent accessibility over nanosecond trajectories.[42,43] The structural comparison therefore constrains, but does not establish, the origin of these perturbations.

The identity of the PEG-responsive residues connects the two halves of this study directly. The hydrophobicity-weighted structural metric assigns its largest flap-tip weights to Ile47, Ile50, Phe53, Ile54, and Val56, and these residues—together with the K45/I50 composite feature—are represented among the strongest PEG 8000 responders (I54, F53, V56, and the composite feature) at 100 g/L. The residues that the structural survey predicts gain the most solvent-exposed hydrophobic area upon flap opening are therefore among the same residues whose amide environments PEG perturbs most in solution. This correspondence is qualitative: the HSQC titration does not resolve open from closed conformers, and CSP magnitude reflects the population-weighted average environment rather than direct occupancy of any single conformational state. It nevertheless provides a concrete, residue-level link between the conformationally gated exposure calculated from structures and the cosolute-engagement behavior observed by NMR. This correspondence concerns which residues are engaged, not the direction of any conformational shift: pulsed EPR shows that cosolutes alter CW lineshapes at K55C without changing the DEER-reported flap ensemble, so PEG engages the surface presented by the pre-existing conformational distribution rather than enriching open states.[12,56]

The analysis also reveals that resonances that retained or gained intensity in PEG were not randomly distributed. They coincided with the residues previously shown to be flexible on the sub-nanosecond timescale in free HIV-1 PR (flap tips 49–53, flap elbows 37–41, and T80).[4] At 50 and 100 g/L PEG, this set had median within-spectrum relative intensities of 1.26 and 1.65, respectively, compared with 0.99 and 0.98 for all other resonances (Mann-Whitney p < 1e-5), and it already gave the most intense peaks in the no-solute spectrum. Because transverse relaxation from overall tumbling scales with the backbone order parameter [37], a crowder-induced increase in effective rotational correlation time should attenuate rigid residues more than residues with extensive fast internal motion. The relative intensity pattern therefore supports preserved flap-tip mobility in PEG. We note, however, that a contribution from reduced microsecond-millisecond exchange [4,14] cannot be excluded without relaxation measurements.

### 2.5. Ficoll and Sucrose Provide Distinct Comparison Responses

Ficoll 400 produced strong attenuation with comparatively little peak displacement, consistent with a primarily global spectral effect under the conditions examined. This pattern does not rule out transient Ficoll–protein contact, but it provides little evidence for a discrete Ficoll-responsive surface in the current data. In contrast, sucrose retained a more interpretable spectrum than PEG 8000 at 150 g/L and produced small residue-dependent shifts with little loss of resonances. After removing the uniform spectral offset (see Methods), the sucrose CSPs are small: the median offset-corrected CSP is 0.009 ppm at 250 g/L, comparable to Ficoll 400 at the same concentration, and the shifts show no significant enrichment in the flap region. Sucrose therefore produces weak, largely nonselective perturbations of the amide environment and should not be described simply as a weaker version of the PEG response.

## 3. Discussion

### 3.1. A Structurally Graded Surface and a PEG-Responsive Solution Region

The structural analysis identifies a solvent-exposed flap-region surface whose hydrophobic component varies substantially across the HIV-1 protease structural landscape. Hydrophobic-weighted SASA increases from 411 Å² in the closed crystal structure to 850 Å² in the wide-open crystal structure, reaching 1049 Å² in the selected simulation-derived wide-open conformation. The disproportionate contribution of Ile50 and Ile50′ makes this surface especially sensitive to flap geometry, while the curled structures show that exposure is not encoded by any single conventional flap-opening distance.

The HSQC data add a complementary observation: the same general flap region is among the protein surfaces responsive to PEG 8000 in solution. At PEG concentrations where assignment-level analysis remains feasible, several flap-region crosspeaks show CSPs, attenuation, or loss of tracking (Figure 6). I54 is the clearest resolved flap-tip reporter at 100 g/L PEG. However, the PEG response also includes non-flap sites, and global loss of trackability dominates at 150 g/L. Therefore, the present data identify a flap-proximal PEG-responsive component rather than a uniquely flap-specific PEG-binding surface.

Together, these datasets support a candidate-interface model. The structural calculations show that flap opening changes hydrophobic surface availability, and the NMR measurements show that the flap region is chemically responsive to solution composition. They do not directly demonstrate that PEG selects an open flap state, that the magnitude of PEG response scales with flap exposure, or that the flap surface mediates protein–protein association. Answering those questions requires direct comparisons between constructs or conditions with independently established differences in flap conformational ensembles.

Chemical shift perturbation and resonance intensity are independent observables that report on physically different quantities, and comparing them provides a framework for interpreting the cosolute titrations. The amide chemical shift reports the population-weighted, time-averaged magnetic environment of a given N–H vector. In the fast-exchange limit, Δδ_obs = p_b·Δδ_max, so the perturbation size scales with the fractional population of the perturbed state.[44] The identity of the perturbed residues constrains where the interaction occurs, and the direction of the ¹H and ¹⁵N shift components reflects the nature of the perturbed environment. Resonance intensity is governed instead by transverse relaxation, R₂ = R₂⁰(τ_c) + R_ex. The first term increases with the rotational correlation time, and therefore with solvent viscosity, but fast internal motion damps it, so rigid backbone sites are attenuated more than flexible ones.[37] The second term arises from exchange between magnetically inequivalent states.[44] A cosolute acting purely through excluded volume and viscosity is therefore expected to attenuate resonances broadly, in proportion to their motionally restricted R₂, without introducing chemical shift changes.[9,11] A cosolute that associates with the protein surface, even weakly, is expected to add residue-specific shifts at the contact surface.[15,16] Where the shift difference and exchange rate allow, it may also add a residue-specific R_ex term. Broad attenuation without shifts, and localized shifts with or without selective broadening, are therefore not two magnitudes of a single effect. They are the expected signatures of different mechanisms.[15,17]

Applied to the PEG 8000 titration, this framework separates two components. At 50 and 100 g/L, flap-region resonances shift more than the rest of the protein (median offset-corrected Δδ 0.0061 vs 0.0032 ppm at 50 g/L, p = 0.013; 0.0088 vs 0.0053 ppm at 100 g/L, p = 0.049) yet keep more of their relative intensity (median 1.09 vs 0.99 at 50 g/L; 1.11 vs 0.99 at 100 g/L; Figure 5 and Tables S6 and S7). This is consistent with the higher internal mobility of the flap tips, which reduces their sensitivity to increased τ_c_. At these concentrations, the flap response therefore arises from chemical shift, not selective broadening. Loss of L23, N25, T26, Y59, and L90 between 50 and 100 g/L, and of most resonances by 150 g/L, may reflect exchange contributions, an increased effective τ_c_ from PEG-promoted self-association, or both; single-field data cannot distinguish these. The equivalent analyses of the Ficoll 400 and sucrose titrations largely confirm the framework’s predictions: Ficoll 400 attenuates without residue-specific shifting (median offset-corrected CSP ≤ 0.008 ppm through 250 g/L), whereas sucrose shifts without appreciable loss of resonances.

**Figure 5.**
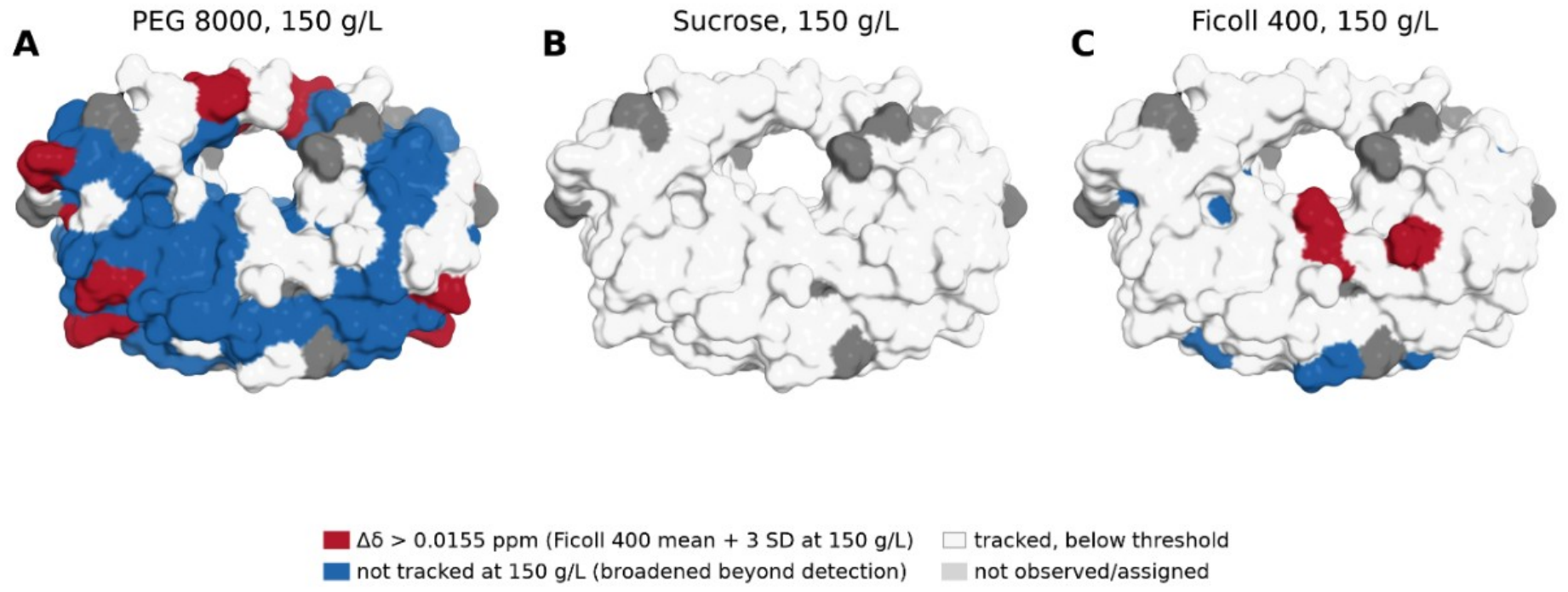
Solute-dependent perturbations at the HIV-1 protease surface. Mapping of ¹H–¹⁵N HSQC responses onto the inhibitor-free HIV-1 PR structure (PDB 1HHP) for HIV-1 PR D25N in the presence of (A) PEG 8000, (B) sucrose, and (C) Ficoll 400, each compared with the solute-free spectrum and the 150 g/L spectrum. We calculated combined chemical shift changes as Δδ = [(Δδ_N²/25 + Δδ_HN²)/2]^(1/2), where Δδ_HN and Δδ_N are the changes in ¹H and ¹⁵N chemical shifts in ppm, following the metric used by Crowley and co-workers for PEG-induced perturbations of cytochrome c.15 Residues with Δδ greater than 0.0155 ppm are colored red; resonances no longer tracked at 150 g/L are colored blue; residues meeting neither criterion are shown in white. We set the threshold at the mean plus three standard deviations of the distribution measured with Ficoll 400, which serves as the non-interacting reference. PEG 8000 perturbs sites on the flap-region hydrophobic surface characterized in Figure 2, along with nearby exposed regions, showing both shifted and untracked resonances across this surface. Sucrose produces small, residue-dependent shifts, with no sites above the perturbation threshold and little peak loss. Ficoll 400 shows almost no site-specific shifting, with only sparse, scattered untracked residues.

**Figure 6.**
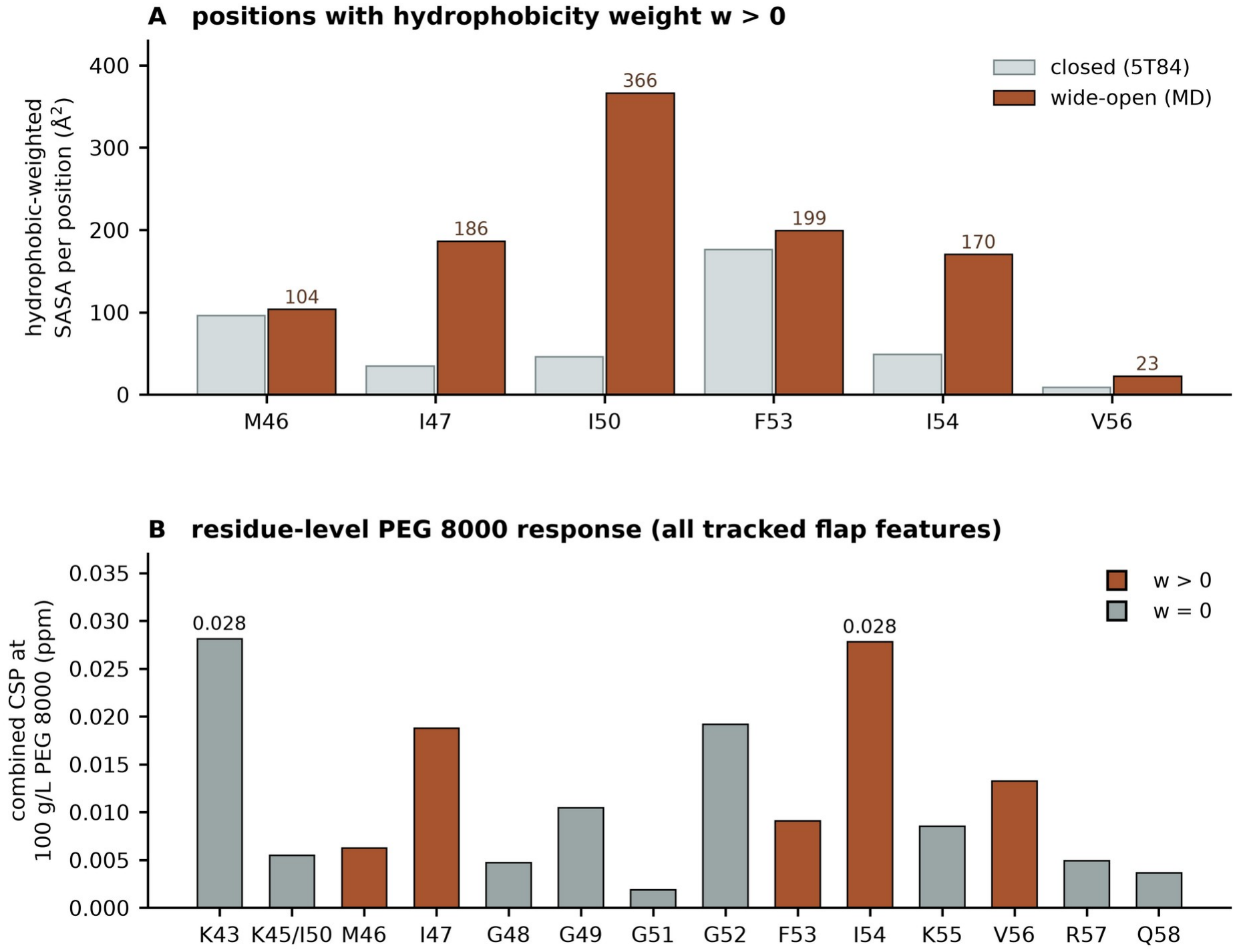
Residue-level correspondence between conformationally gated hydrophobic exposure and the PEG 8000 response. (A) Hydrophobicity-weighted solvent-accessible surface area contributed by each flap-region position with Kyte–Doolittle weight w > 0 (both protomers summed), in the most closed crystal structure (5T84, grey) and in the MD wide-open conformation (rust). Positions with w = 0 contribute zero to the metric by construction. (B) Offset-corrected combined ¹H–¹⁵N chemical shift perturbation at 100 g/L PEG 8000 for all tracked flap-region features (K45/I50 is an unresolved composite crosspeak). The positions that gain the most hydrophobic exposure on flap opening (Ile47, Ile50, Ile54) are among the strongest PEG responders; the response also includes positions with w = 0 (K43, G52). The correspondence identifies shared residue positions, not a cosolute-induced shift toward open states: pulsed EPR shows that cosolutes do not alter the conformational sampling of apo HIV-1 PR, so PEG engages the surface presented by the pre-existing ensemble.[12,56]

Because the residue-level analysis is restricted to resonances that remain trackable, its interpretive reach must be stated explicitly. The disappearance of most backbone amide resonances at high polymer concentration is itself an observation with several possible origins: an increase in the effective rotational correlation time from weak PEG-promoted self-association; chemical exchange, on intermediate to slow timescales, between free and cosolute-bound states or between conformational and association states; or a combination of these. Single-field HSQC titrations cannot discriminate among these mechanisms, and the unobserved resonances could report on conformations or association states not sampled by the visible population. We therefore draw residue-level conclusions only from resonances that remain observable, and we treat intensity loss as a boundary condition on interpretability rather than as evidence for a specific molecular state. Experiments that would separate these mechanisms include ¹⁵N R₁/R₂/heteronuclear NOE relaxation at matched concentrations, which isolates τc changes; concentration- and field-dependent titrations, which expose exchange contributions; and pulsed-field-gradient diffusion measurements, which directly detect self-association.

### 3.2. Relation to Earlier CW EPR and DEER Measurements

The residue-level NMR data provide useful context for earlier CW EPR and DEER measurements at K55C, but they do not require reassigning every prior CW lineshape change to a unique flap-tip contact. K55 lies adjacent to the structural flap-region patch but carries zero weight in the hydrophobic SASA metric. The structural and spin-label observables are therefore spatially proximal yet formally distinct. The published EPR and DEER measurements establish two robust points. First, inhibitor binding shifts the K55–K55′ distance distribution toward a more closed-flap ensemble, with a roughly 3–4 Å decrease in mean interspin distance across multiple labels.[34,45] Second, room-temperature CW lineshapes at K55C change little upon inhibitor binding but respond strongly to several cosolutes. [12] This decoupling is consistent with DEER reporting backbone geometry and CW EPR reporting local label mobility and microenvironment.

The current HSQC results support this division of labor. PEG and other cosolutes can alter the local chemical environment near the flap without measurably changing the mean K55–K55′ distance. Prior pulsed EPR measurements make this point directly: glassing concentrations of cosolutes leave the conformational sampling of apo HIV-1 PR unaltered, and the K55 lineshape changes in PEG- and glycol-based cosolutes were attributed to preferential solute interactions with the label environment rather than to flap closure.[12,56] The HSQC CSPs reported here are consistent with the same reading: PEG engages the flap-tip surface that the pre-existing ensemble presents. If anything, a cosolute acting purely through exclusion would be expected to favor compact flap states; the absence of such compaction, together with residue-specific shifts at the flap tips, argues for direct weak association over exclusion-driven conformational selection. Conversely, structural analysis shows that K55–K55′ becomes insensitive to further opening beyond the semi-open state, even as hydrophobic exposure in the flap region continues to rise. Thus, an unchanged mean DEER distance cannot exclude changes in local surface chemistry or in flap opening within the regime to which the K55–K55′ reporter is relatively insensitive.

The apparent tension between the NMR intensity losses and the homogeneity of the CW EPR lineshapes dissolves once the timescales of the two observables are kept separate. A CW lineshape at K55C reports the rotational motion and local environment of the nitroxide on the nanosecond timescale. A single-component lineshape therefore states that the label samples one environment, or environments interconverting fast on that timescale; it does not report the rotational correlation time of the whole particle. Amide transverse relaxation reports the opposite limit: *R*₂ grows with the effective *τ*_c_ of the tumbling particle and acquires an exchange term, *R*_ex_, from microsecond-to-millisecond interconversion between magnetically inequivalent states. Weak, transient self-association of the kind proposed here acts on exactly the NMR observables and barely touches the EPR one. A small population of short-lived PR–PR encounters, mediated by the exposed flap-tip patch, increases the effective *τ*_c_ experienced by backbone amides and adds *R*_ex_ at interface residues, broadening or extinguishing their resonances, while the K55 nitroxide, whose motion is dominated by local side-chain and linker dynamics, continues to sample a single averaged environment and retains a homogeneous lineshape. Homogeneous EPR lineshapes in cosolutes therefore do not rule out association; they reflect its bound character. Stable, heterogeneous aggregates would be expected to produce a distinct immobilized EPR component, and such a component is in fact observed where association is stronger and longer-lived, as in the darunavir-resistant constructs at pH 5.0. Its absence in the cosolute titrations, alongside residue-selective NMR broadening, is the expected signature of association that is real but weak and rapidly exchanging: visible to NMR through slowed effective tumbling and exchange, invisible to CW EPR because the label never resides long enough in a second environment to resolve one. The two techniques thus bracket the association lifetime from opposite sides, and their combination, rather than either alone, is what makes the transient-association reading the most economical account of the cosolute data.

The more detailed ranking of CW amplitudes across labels, the proposed MSL surface-contact hypothesis, and the mechanistic assignment of each prior CW response are best retained as supporting interpretation rather than as central evidence. The present experiments cannot, however, separate direct PEG surface association from altered hydration, polymer-network effects, depletion interactions, or other solution-mediated contributions. Nor can the current PEG data justify attributing every missing 150 g/L feature to exchange broadening. A polymer-molecular-weight series at a matched repeat-unit concentration, measurements across the PEG overlap concentration, field-dependent lineshape analysis, and replicate-based CSP uncertainty estimates would help distinguish among these alternatives.

### 3.3. Implications for Candidate Interfaces and Higher-Order Behavior

The structurally graded flap-region surface is a plausible candidate interface for weak, condition-dependent interactions. Its exposure varies across the structural landscape, and the flap region is among the PEG-responsive regions in solution. These observations provide a molecularly defined hypothesis for why solution composition, sequence variation, or other perturbations of flap conformational sampling could influence higher-order behavior.

This interpretation remains deliberately limited. The present work does not establish liquid–liquid phase separation, a protein self-association interface, or a PEG-induced shift in the flap conformational ensemble. PEG can alter protein-surface chemistry and promote association through depletion or confinement effects; therefore, a PEG-responsive surface is not necessarily the protein–protein contact surface. Demonstrating a conformationally gated self-association interface will require experiments that decouple flap exposure from cosolute chemistry, such as a matched PEG titration across constructs with independently defined flap ensembles, protein-concentration series without PEG, or targeted mutation of hydrophobic residues in the flap region.

### 3.4. Practical Implications

For HIV-1 protease measurements under crowded or cryoprotective conditions, the data argue against treating Ficoll, PEG, and sucrose as interchangeable additives. Ficoll 400 produces a predominantly global attenuation response under the conditions examined. PEG 8000 produces extensive, concentration-dependent loss of trackable amide resonances, together with heterogeneous CSPs at lower concentrations. Sucrose produces smaller, residue-dependent changes that should be quantified using the same assignment-level, uncertainty-aware framework before mechanistic interpretation. These distinctions matter for choosing additives in NMR, EPR, DEER, and related biophysical experiments.

Earlier CW EPR work found that K55C lineshapes respond strongly to glycerol, PEG, and sucrose, and only weakly to Ficoll 400; the HSQC data reproduce that pattern at higher resolution with the higher-mass polyether.[12] After removing the uniform spectral offset, sucrose produces only small residue-specific shifts despite an osmolality more than ten times that of PEG 8000 at the same weight concentration, whereas PEG 8000 produces both larger shifts and the earliest loss of resonances. Perturbation amplitude therefore anti-correlates with osmotic pressure across this pair, and no bulk solvent-activity variable accounts for the excess PEG response. Because osmolality and viscosity are bulk properties that cannot select which residues shift, the flap-enriched component of the PEG perturbation is consistent with weak physical association at the flap-region surface.

Chain overlap is a third bulk variable that distinguishes the two polymers and opposes molecular weight.[46] PEG 8000, with a radius of gyration near 3.7 nm [47], enters the semidilute entangled regime near 60 g/L, so the 150 g/L analysis point lies well above its overlap concentration. Ficoll 400, despite a nominal molecular weight fifty times larger, is compact — intrinsic viscosity approximately 0.17 dL/g, Stokes radius reported between 7 and 10 nm [48] — and remains at or below overlap over much of its range (Table 1). As a small-molecule cosolvent, sucrose has no analogous crossover. The three cosolutes therefore span three distinct physical regimes: a concentrated cosolvent, a semidilute entangled polymer network, and a suspension of compact particles at or below overlap.

This distinction carries a mechanistic prediction. Perturbations originating in the polymer network — depletion or confinement within a mesh of correlation length *ξ* — should change character near *c*\*, the polymer mass concentration at which coils begin to interpenetrate, since the mesh does not exist below *c*\*. By contrast, perturbations arising from association between the protein surface and individual polymer segments should scale with segment concentration and show no feature at *c*\*, because segment density at fixed weight percent is independent of chain overlap.[46] Independent evidence favors the second assignment: chemical shift perturbations in cytochrome c were indistinguishable for PEG 3350, 8000, and 20 000,[15] across which *c*\* varies by nearly an order of magnitude. A mechanism requiring chain overlap cannot be independent of molecular weight in that way. Whether the flap-tip perturbations reported here show a feature at *c*\* directly tests whether the existing 50 g/L-resolution titration series is well positioned to answer it.

### 3.5. A Division of Labor among Observables

The three measurements applied to this system probe different length scales, motional windows, and aspects of the same locus. Table 2 and Figure 7 outline that division of labor, together with each method’s principal blind spot. In brief, DEER reports backbone geometry with little sensitivity to label identity or local environment; CW EPR at K55C reports local motional and microenvironmental changes at the flap surface; and ¹H–¹⁵N HSQC identifies which residues and surfaces a given cosolute engages while simultaneously distinguishing — through the pattern of shifts and intensities set out above — whether that engagement is site-specific or instead a consequence of altered bulk solution properties.

**Table 2.** Complementary sensitivity of the three spectroscopic observables applied to HIV-1 PR at or near the flap tips. The hydrophobicity weighting used for the structural metric is defined in footnote a and is computed from residue hydrophobicity and structure, not from spectroscopic data.

|  | **DEER, K55C–K55′C** | **CW EPR, K55C** | **<sup>1</sup>H–<sup>15</sup>N HSQC** |
|---|---|---|---|
| Reported quantity | interspin distance and distribution | nitroxide reorientational freedom | per-residue amide environment |
| Spatial scale | 20–50 Å, intermonomer | within a few Å of the label | whole protein, residue resolution |
| Motional window | frozen solution; conformational populations | sub-ns to ns | ps–ns via R<sub>2</sub>; µs–ms via exchange |
| Sensitive to label chemistry | no; four labels agree within error | yes; strongly | not applicable |
| Response to inhibitor binding | 3–4 Å decrease in mean distance | essentially none | not measured here |
| Response to cosolutes | none detectable | strong; order glycerol > PEG > sucrose > Ficoll | strong and residue-selective for PEG; small residue-dependent shifts for sucrose; intensity-only for Ficoll |
| Lys55 weight in the structural hydrophobicity metric<sup>a</sup> | — | — | zero (KD = −3.9)<sup>a</sup> |
| Principal blind spot | insensitive above the semi-open state | cannot distinguish backbone change from surface contact | cannot separate exchange broadening from a long-τc bound state at one field |

<sup>a</sup> The hydrophobicity weighting w = max(KD, 0)/4.5 is computed from Kyte–Doolittle residue hydrophobicity and structure, not from HSQC data. Lys55 (KD = −3.9) contributes exactly zero to the flap-tip hydrophobic-weighted patch, so the SASA metric and the K55C spin-label observable are formally independent at the same locus.

**Figure 7.**
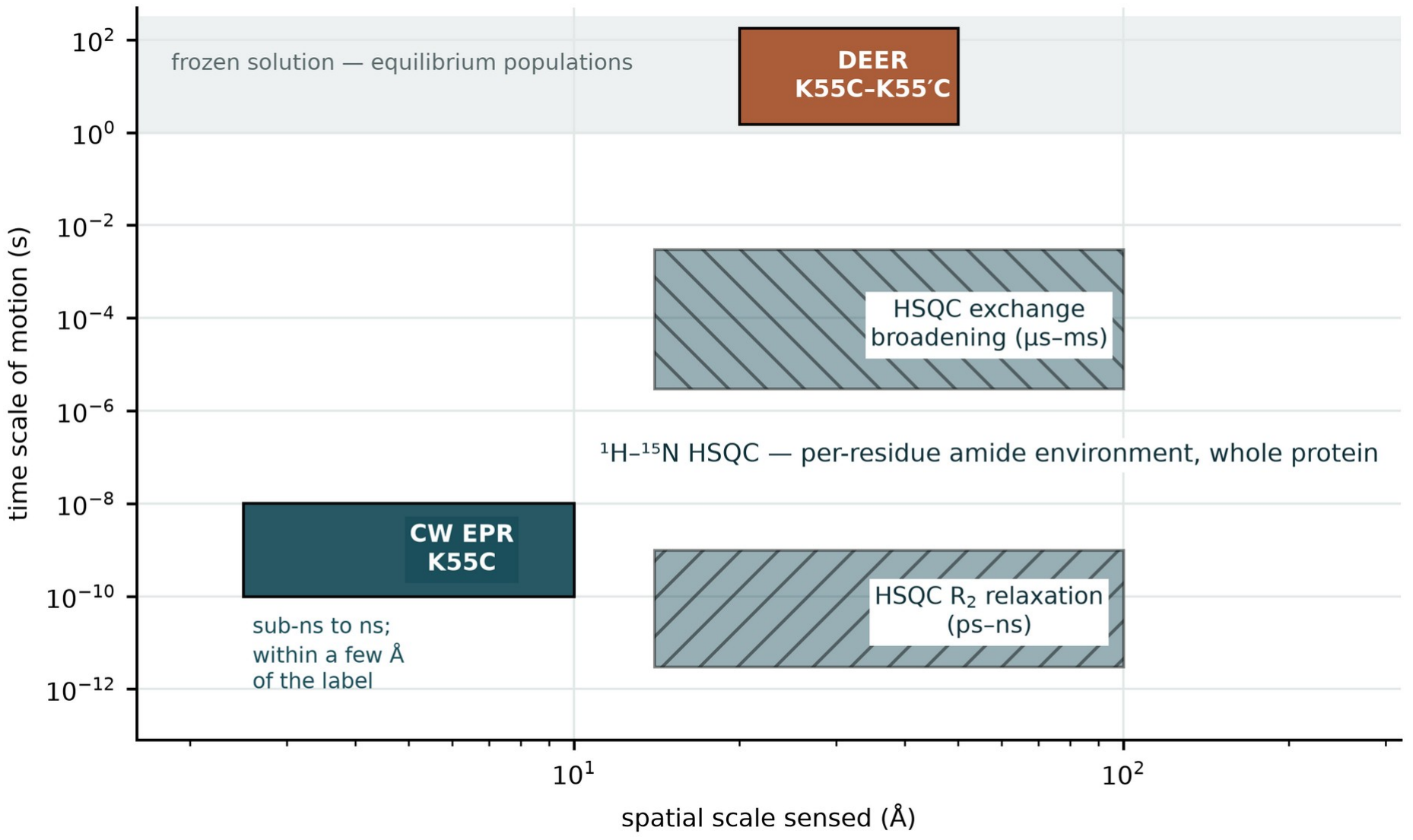
Spatial and temporal windows of the three spectroscopic observables applied to HIV-1 PR at or near the flap tips (cf. Table 2). DEER reports 20–50 Å interspin distances in frozen solution (equilibrium conformational populations); CW EPR reports sub-ns to ns nitroxide reorientational motion within a few Å of the K55C label; ¹H–¹⁵N HSQC reports per-residue amide environments across the whole protein, sensitive both to ps–ns transverse relaxation and to µs–ms exchange. The K55C spin-label site reports on the same locus that the hydrophobicity metric weights as zero (Lys55), so the structural and spectroscopic observables are formally independent at that position.

One feature of the metrics makes the EPR and structural observables formally independent. Because the hydrophobic weighting used here is w = max(KD,0)/4.5, only Met46, Ile47, Ile50, Phe53, Ile54, and Val56 contribute to the flap-tip patch, and Lys55 — the spin-label attachment site — carries exactly zero weight. The label site is hydrophobically silent in that metric, so the graded flap-tip patch and the spin-label report are independent observables at the same locus rather than two views of the same residues. The two structural observables also sample different regions of the conformational landscape. Comparison of DEER distance distributions with molecular dynamics ensembles[49] shows that the uninhibited protease populates interspin distances not represented in any deposited crystal structure, and that reproducing the measured distribution requires ensembles containing a fully open, active-site-accessible conformation — which is why simulation-derived conformations are included alongside the crystallographic series here. The crystallographic series grades hydrophobic exposure across the range covered by the structural record, while DEER reports on states beyond it. The two are complementary, and neither alone describes the surface a cosolute encounters in solution. This framework supports a three-regime interpretation of the spectroscopic behavior of HIV-1 PR: inhibitor-induced backbone conformational change, detected primarily by DEER; cosolute-induced change in the local flap-surface environment, detected by CW EPR at K55C and now localized residue by residue by ¹H–¹⁵N HSQC; and pre-condensate or condensate-like regimes, in which CW EPR, DEER, and (dynamic light scattering) DLS all report heterogeneous, immobilized, and enlarged states that excluded volume alone cannot account for.

### 3.6. A Conformationally Gated Surface as a Candidate Interface for Higher-Order Association

The interaction surface defined here also provides a framework for interpreting HIV-1 PR’s higher-order solution behavior under crowded conditions. In previous and ongoing work, selected HIV-1 PR samples have shown reversible line broadening in CW EPR, increased hydrodynamic size by DLS, and heterogeneous DEER distance distributions under conditions initially attributed to aggregation. The present data identify a specific molecular surface that could mediate this behavior: a solvent-exposed hydrophobic region at the flap tips that small cosolutes engage, lies directly beneath the K55C spin-label site, and whose exposure is not fixed. Hydrophobic-weighted exposure of this patch increases across the closed, semi-open, curled, open, and wide-open series, from 411 Å² to 850 Å² among the crystal structures and to 1049 Å² in the simulated wide-open state, driven predominantly by Ile50 and Ile50′. If this surface mediates intermolecular contact, then the propensity for such contact is conformationally gated (Figure 7), and any perturbation that shifts the flap ensemble toward more open states — drug-resistance mutations, subtype polymorphism, reduced pH, or the absence of inhibitor — should increase it. This links a structural metric to a solution phenomenon and yields a directly testable prediction. The relevant sequence panels already exist: DEER-characterized drug-resistant and subtype variants of this enzyme span most-probable interflap distances from roughly 30 to 41 Å [5–8,32], and constructs whose semi-open population falls below half exhibit measurably impaired activity.

Several limitations affect this interpretation. First, we did not perform droplet imaging, phase-boundary determination, or fluorescence recovery measurements, so these data do not confirm liquid–liquid phase separation, and the reversibility and material state of the higher-order species still require investigation. Second, more fundamentally, the cosolutes perturb the system in two ways that the current experiments do not distinguish. Although the PEG 8000 response is consistent with weak association at the flap-tip surface, PEG also acts as a depletion agent that promotes protein self-association through excluded volume effects, independent of specific contact. Therefore, site-specific engagement of a hydrophobic patch by PEG does not necessarily mean that HIV-1 PR self-associates via that patch; a cosolute occupying the patch could compete with protein–protein contact at the same site. Confirming this surface as a self-association interface requires additional evidence — such as concentration-dependent self-association at these residues, mutational disruption experiments, or demonstrating that the phase boundary shifts with variants that alter flap opening. Third, the construct used includes the Q7K substitution, which introduces a surface positive charge not present in the wild type and could influence electrostatically driven interactions at the low pH used.

Multivalent weak interactions are important for percolated condensate networks, but the relevant valence depends on the assembly unit.[50] An isolated HIV-1 PR homodimer presents two flap-tip patches, one on each protomer (Figure 7D). Flap opening increases the accessible area and interaction strength of these two patches without increasing their number. Thus, this surface alone could support pairwise or linear PR–PR association, but it would not by itself establish the higher connectivity required for a branched network.[51] Effective valence could increase if PR forms a reversible dimer-of-dimers or other discrete oligomer, presenting four flap-tip patches on the resulting particle. Alternatively, additional PR surfaces, pH-dependent electrostatic interactions, or multivalent viral partners such as nucleic acids and Gag/Gag-Pol assemblies could provide network connectivity. The flap-tip patch is therefore best viewed as a conformationally gated adhesive element whose exposure can tune PR association, rather than as a sufficient standalone driver of condensate formation.

**Figure 8.**
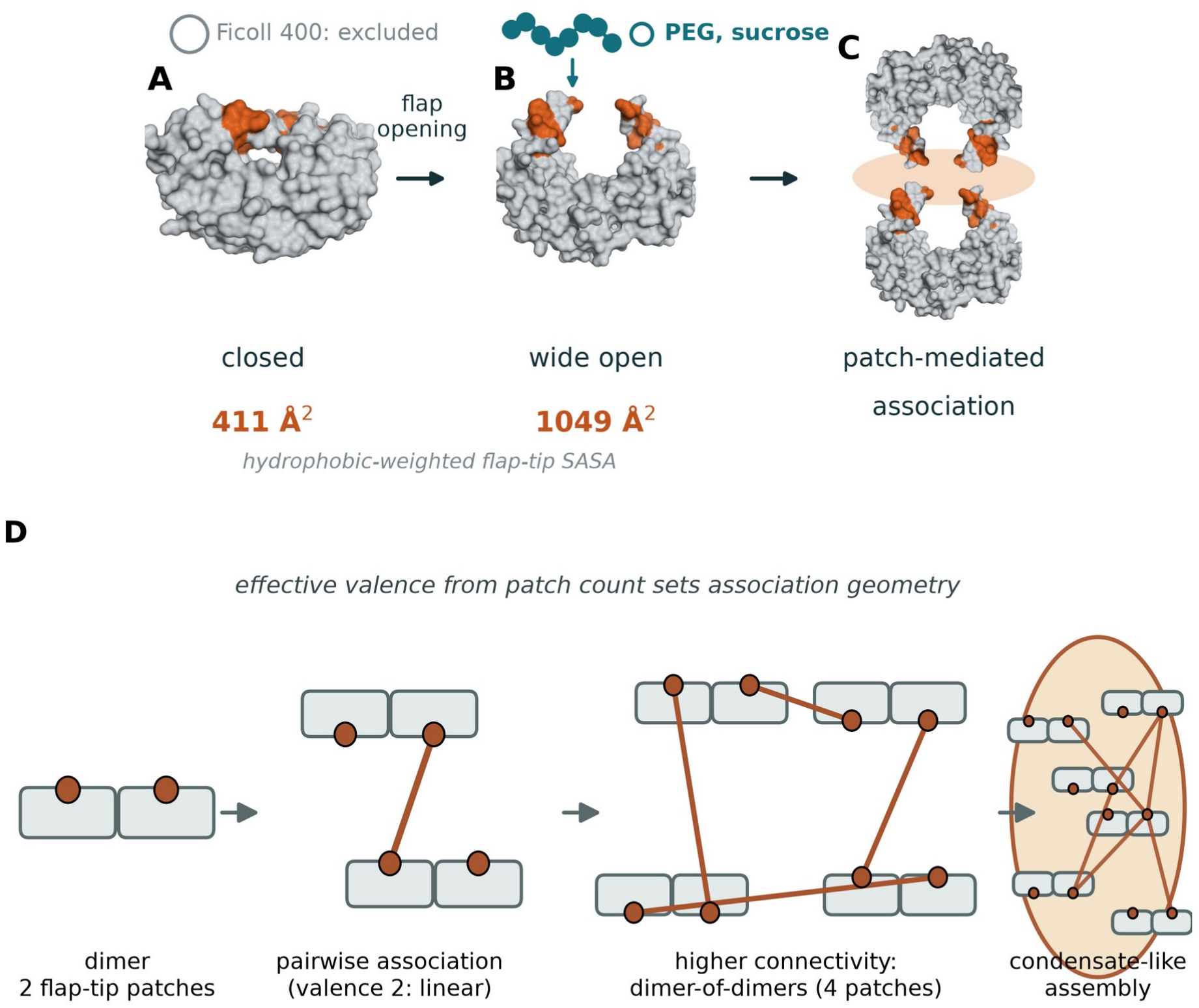
A conformationally gated candidate interface for condensate-like assembly of HIV-1 PR. (A– C) Flap opening gates the hydrophobic flap-tip patch (orange), raising hydrophobic-weighted flap-tip SASA from 411 Å² (closed) to 1049 Å² (wide open); small cosolutes (PEG, sucrose) engage the exposed surface whereas Ficoll 400 is effectively excluded, and patch-mediated association can follow. The model does not require that cosolutes open the flaps: gating is a property of the flap ensemble set by sequence, pH, and ligation state, and pulsed EPR shows that cosolutes leave the apo conformational sampling unchanged.[12,56] (D) Effective valence from patch count determines association geometry: an isolated dimer presents two flap-tip patches and supports pairwise or linear association; a dimer-of-dimers, additional PR surfaces, or multivalent viral partners raise the effective valence required for branched, condensate-like networks. The schematic is conceptual and does not imply a specific docked structure.

Despite these caveats, the central point remains clear: HIV-1 PR has a distinct, conformationally graded hydrophobic surface that is accessible to solvent. Small cosolutes can reach and significantly alter its local environment, while larger macromolecular crowders cannot and have little effect. Structurally and physicochemically, this surface is poised to participate in the weak, reversible intermolecular contacts required for condensate-like assembly. It provides a tangible molecular explanation for why specific solution conditions and sequence backgrounds may promote reversible higher-order association of HIV-1 PR in the crowded environment of the maturing virion.

An immediate question for this candidate interface is how robust it is to sequence variation, because the flap positions that carry the hydrophobic exposure signal—and several of the strongest PEG responders—are precisely the positions at which HIV-1 PR is free to vary. Saturation mutagenesis of the flap region showed that Met46, Phe53, and Lys55 are the most substitution-tolerant positions, with Met46 and Phe53 presenting hydrophobic side chains on the solvent-exposed face of the flap, whereas Ile47, Ile50, Ile54, and Val56 face the active site and tolerate only conservative hydrophobic substitutions, and the glycine-rich tip (Gly48–Gly52) is essentially invariant.[57] Consistent with that tolerance profile, positions 46, 47, 50, 53, and 54 are the classical flap resistance positions, and mutation frequencies at 46, 53, and 54 rise from well under 1% in untreated isolates to 15–51% after exposure to multiple protease inhibitors.[58] Across group M subtypes the flap-tip sequence itself is nearly invariant: the polymorphisms that distinguish subtype C from subtype B, for example, lie in the fulcrum, hinge, and hydrophobic core and act allosterically, shifting the conformational ensemble— and therefore patch exposure—rather than changing the patch composition.[6,28,38] The substitutions that do occur at patch positions are overwhelmingly hydrophobic-to-hydrophobic (M46I/L, I47V, I50V, F53L/Y, I54V/L), so the candidate interface is expected to persist across circulating and drug-resistant variants, with quantitative rather than qualitative changes in exposure.

Table 3 quantifies that expectation. Common single substitutions were modeled in both protomers of the closed (5T84), semi-open (1HHP), and MD wide-open structures, with each mutant side chain rebuilt and locally minimized before recalculation of the hydrophobic-weighted flap-tip SASA. Substitutions that preserve the hydrophobicity weight class of the native residue (I47V, I50V, I54V) shift the closed- and semi-open-state metric by amounts at or below the ≈25 Å² reproducibility threshold, M46I and M46L—which move residue 46 from the 0.422 Met weight class into the fully hydrophobic class—raise it by 104–127 Å², and substitutions that remove the hydrophobic weight at their position (F53Y, I54T) lower it sharply. The deposited structures that carry flap substitutions natively span the same range: MDR769 (1TW7; M46L/I54V) at 850.0 Å², PR20 (3UF3; I47V/I54L) at 769.5 Å², and the darunavir-resistant curled variant (5B18; M46I/I47V/I50V/F53L/I54V/Q58E) at 716.5 Å², confirming that heavily mutated, drug-pressured flap sequences retain a substantial patch. [24–26] These calculations also rank the most informative constructs for the next round of cosolute HSQC comparisons: M46I and F53L are predicted to raise semi-open exposure the most (+120 and +59 Å², respectively), whereas I54V is predicted to be nearly neutral (+14 Å²); this three-construct panel brackets the hydrophobicity metric and tests directly whether the PEG response tracks the modeled patch exposure.

**Table 3.** Predicted hydrophobicity-weighted flap-tip SASA (Å²) for common flap variants. Single substitutions (both protomers) were modeled in the closed (5T84), semi-open (1HHP), and MD wide-open structures; values in parentheses are changes relative to the wild-type sequence of the same structure.

| **Variant** | **Closed (5T84)** | **Semi-Open (1HHP)** | **Wide Open (MD)** |
|---|---|---|---|
| WT | 411.0 | 624.7 | 1048.7 |
| M46I | 538.1 (+127.1) | 745.0 (+120.3) | 1109.7 (+61.0) |
| M46L | 532.7 (+121.7) | 728.6 (+103.9) | 1105.0 (+56.3) |
| I47V | 411.3 (+0.3) | 636.7 (+12.0) | 997.7 (−51.0) |
| I50V | 409.2 (−1.8) | 626.6 (+2.0) | 956.5 (−92.2) |
| F53L | 419.4 (+8.5) | 684.1 (+59.4) | 1041.9 (−6.8) |
| F53Y | 233.3 (−177.7) | 459.0 (−165.7) | 834.6 (−214.1) |
| I54V | 410.7 (−0.2) | 638.1 (+13.5) | 1002.7 (−45.9) |
| I54T | 368.1 (−42.8) | 546.5 (−78.1) | 876.3 (−172.4) |
| M46I/I54V | 532.3 (+121.3) | 734.4 (+109.7) | 1089.4 (+40.8) |

Mutant side chains were rebuilt with PDBFixer and relaxed by restrained energy minimization before FreeSASA recalculation (Materials and Methods). The metric responds to both side-chain identity and geometry: M46I and M46L move residue 46 from the 0.422 Met weight class into the fully hydrophobic class, while F53Y and I54T remove the hydrophobic weight at their positions. Deposited structures carrying flap substitutions natively—MDR769 (1TW7; M46L/I54V), PR20 (3UF3; I47V/I54L), and the darunavir-resistant curled variant (5B18; M46I/I47V/I50V/F53L/I54V/Q58E)—measure 850.0, 769.5, and 716.5 Å<sup>2</sup>, respectively.[24–26]

### 3.7. Experimental and Conceptual Implications

This study provides practical insights for HIV-1 PR biophysics experiments. None of the three cosolutes tested is spectroscopically neutral in all respects. Ficoll 400 broadly attenuates signal intensity but, like PEG 8000, retains relatively more signal at the flap tip. PEG 8000 causes the largest residue-dependent shifts and the most severe signal loss. Sucrose causes small residue-dependent shifts with little peak loss, so it should not be assumed harmless when selecting EPR, NMR, or cryoprotective conditions. The study is limited by its use of a single subtype B D25N construct and a small cosolute panel; testing other variants will be crucial for evaluating conformational-gating predictions and the universality of surface chemistry. Future work should distinguish surface engagement from depletion effects, visualize higher-order species, and combine multiple techniques to study phase transitions. The key question is whether the flap hydrophobic patch remains accessible in condensates, which could affect inhibitor effectiveness in crowded environments.

## 4. Materials and Methods

### Protein expression, purification, and labeling

For NMR experiments, HIV-1 PR samples were derived from the subtype B reference sequence and contained the catalytic-inactivating substitution D25N together with the stabilizing mutations Q7K, L33I, and L63I and the cysteine substitutions C67A and C95A (D25N/Q7K/L33I/L63I/C67A/C95A), with no engineered cysteine for spin labeling. The D25N substitution preserves the native homodimeric fold and flap dynamics while preventing autoproteolysis during prolonged NMR data collection. The protease was expressed in *Escherichia coli* from a codon-optimized gene, isolated from inclusion bodies, purified under denaturing conditions, and refolded by rapid dilution into acidic buffer followed by buffer exchange into sodium acetate, following our previously established protocols;[49] full details are provided in Supplementary Methods.

Previously acquired EPR and DEER datasets referenced in this work used the related D25N/Q7K/L33I/L63I/K55C/C67A/C95A construct, which carries a unique cysteine at position 55 for site-directed spin labeling in addition to the substitutions above.[12] This background preserves the folded dimeric state and flap conformational responsiveness while preventing autoproteolysis during long EPR experiments. Expression, purification, and spin-labeling details for that construct are given in Supplementary Methods and in the prior publications cited.

### Cosolute solutions

Sucrose, poly(ethylene glycol) 8000, and Ficoll 400 were prepared as concentrated stocks in 2 mM sodium acetate, pH 5.0 — Ficoll 400 at 30% w/v, dissolved at 42 °C, and sucrose and PEG 8000 at 60% w/v — and added to protein samples to the indicated final concentrations. These three cosolutes were selected because each has been used as a crowding, osmolytic, or stabilizing additive in prior biophysical studies of HIV-1 PR and of aspartyl proteases more generally, and because together they span a range of molecular weight, polymer architecture, and polarity while remaining compatible with the low-ionic-strength acetate buffer required for HIV-1 PR stability at pH 5.0. Ficoll 400 is a cross-linked copolymer of sucrose and epichlorohydrin with a nominal molecular weight of 400 kDa; PEG 8000 is a linear polyether with a molecular weight of 8 kDa; sucrose (342 Da) is the sugar from which Ficoll is built, allowing direct comparison of the monomeric and cross-linked forms of the same chemistry. We chose concentrations that overlap those used in the earlier EPR and DEER experiments reinterpreted here, so we could compare the NMR and spin-label datasets on a common footing.

### ¹H–¹⁵N HSQC NMR spectroscopy

Uniformly ¹⁵N-labeled HIV-1 PR was prepared in the D25N/Q7K/L33I/L63I/C67A/C95A background as described above, without attachment of a paramagnetic spin label. NMR samples contained 125 µM HIV-1 PR monomer (62.5 µM dimer) in 2 mM sodium acetate, pH 5.0, 5% D₂O. We added cosolutes from the concentrated stocks described above to final concentrations of 0–300 g/L in 50 g/L increments for PEG 8000 and Ficoll 400, and 0– 250 g/L in 50 g/L increments for sucrose, checking the sample pH after each addition and correcting it if needed. The 300 g/L PEG 8000 spectrum and its 250 g/L counterpart retained no trackable backbone amide resonances, and the 300 g/L Ficoll 400 spectrum retained only 4 of the 86 reference features; these endpoint spectra are included in the tracking tables (Tables S4–S7) but do not support residue-level CSP analysis. We made all cross-cosolute comparisons at a common analysis concentration of 150 g/L.

### Two-dimensional ¹H–¹⁵N HSQC spectra were acquired at 20 °C on a Bruker Avance II 600 MHz spectrometer equipped with a 5 mm cryogenic probe

The spectra were collected in April and May 2009 and were previously described only in the doctoral dissertation of M. E. Blackburn [36]; we performed the peak tracking and analysis reported here for this study. Spectral widths were 13.0 ppm (¹H) and 38.0 ppm (¹⁵N), with 192 ¹⁵N increments (89 for 50 g/L sucrose) and a number of transients that varied between spectra (4–32). Spectra were processed to 2048 × 512 points in ACD/Labs, and the processed matrices were used for all analyses. ¹H chemical shifts were referenced to DSS in every sample. The ¹⁵N dimension was not independently referenced; absolute ¹⁵N shifts therefore follow the spectrometer’s default calibration and are not directly comparable with IUPAC-referenced values. All spectra in the series share a single axis calibration, so chemical-shift changes within each titration are measured in a common, lock-defined frame.

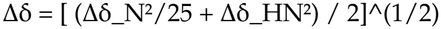

where Δδ_HN and Δδ_N are the changes in ¹H and ¹⁵N chemical shift in ppm. This is the weighting used by Crowley and co-workers for the cytochrome c–PEG system [15], adopted here so that the two datasets are directly comparable. In the PEG 8000 and sucrose spectra, every resonance in a given spectrum showed a common displacement that grew with cosolute concentration, whereas Ficoll 400 showed essentially no displacement. Because we did not individually re-reference each spectrum, this displacement reflects a cosolute-dependent change in the amide environment or in the lock-solvent resonance rather than differential referencing; its ¹H and ¹⁵N components differ in magnitude and, for PEG 8000, in sign, so a lock shift alone does not account for it. The per-spectrum median Δδ_H and Δδ_N of tracked features were therefore subtracted before residue-specific CSPs were calculated; uncorrected values and the per-spectrum offsets are given in Table S4. This correction would also remove any genuine shift shared equally by all residues. We considered residues significantly perturbed when the corrected Δδ exceeded the mean plus three standard deviations of the Ficoll 400 distribution at the same concentration (0.0155 ppm at 150 g/L). We note that the cytochrome c study applied no threshold [15], so the residue counts reported here are conservative relative to that work. We mapped residues with significant combined perturbations and residues broadened beyond detection over the titration onto the HIV-1 PR structure to identify solvent-exposed surfaces that preferentially interact with different classes of cosolutes. Titration spectra are provided in the Supporting Information (Figures S2-S3).

For each cosolute series, we tracked peak positions and intensities across the titration relative to the solute-free reference spectrum. The reference assignments of D25N HIV-1 PR[36,52] gave 86 resolved features; seven pairs of resonances that overlap or merge as lines broaden (L5/V11, K7/D30, R8/E21, K14/I62, L24/E65, K45/I50, and G78/R87) were each treated as a single composite feature. Noise (σ) was estimated for each spectrum from a signal-free region (¹H −1.4 to 1.5 ppm) as 1.48 times the median absolute deviation. A feature was scored as trackable if its height was at least 5σ and the assigned maximum was not closer to another feature; features that had been lost were reacquired only at 8σ, and positional steps between consecutive concentrations were capped at 0.03 ppm (0.025 ppm for weak 5–8σ peaks, which are flagged as low confidence). Missing features are reported as untracked and are not classified as exchange broadening or loss beyond detection. Because spectra differ in transient number and noise level, we do not report absolute intensity ratios between spectra; instead, we divide each feature’s signal-to-noise ratio by its reference signal-to-noise ratio and then divide by the median of that ratio across all tracked features in the same spectrum, yielding a within-spectrum relative intensity. The flap region was defined a priori as residues 43–58, consistent with the structural SASA analysis; the K45/I50 composite feature is included once and is not attributed uniquely to either residue. We compared flap and non-flap distributions using two-sided Mann-Whitney tests and Fisher’s exact tests; these comparisons are descriptive and not corrected for multiple comparisons.

Structural SASA and geometry analysis of flap-tip conformational states. Solvent-accessible surface area was calculated with FreeSASA 2.2.1[53] using the Lee–Richards algorithm [54], a 1.4 Å probe, 20 slices, and ProtOr radii, for the flap-tip region (residues 43–58, both chains) of of ten inhibitor-free (apo) HIV-1 PR crystal structures, five from untreated sequences (5T84, 3IXO, 1HHP, 3U71, 2R8N) and five drug-pressure-selected (5B18, 3UF3, 4NPU, 1TW7, 5T2E), and two conformations extracted from molecular dynamics simulation of the apo enzyme, twelve coordinate sets in total. We prepared all coordinates as protein-only dimers, removing crystallographic waters, ions, ligands, and alternate conformers; we generated biological dimers by BIOMT expansion where the deposited asymmetric unit contains a single monomer, as for 1HHP. For entries requiring chain renumbering or biological-assembly expansion (5T2E, 2R8N, 3U71, 4NPU), we constructed and verified dimers to resolve all sixteen flap-tip positions before reporting values. Per-residue SASA was weighted by normalized Kyte–Doolittle hydrophobicity, w = max(KD,0)/4.5, and summed across the patch to give a hydrophobic-weighted flap-tip SASA for each conformation. Under this weighting, only Met46, Ile47, Ile50, Phe53, Ile54, and Val56 contribute; Lys55, the spin-label attachment site, carries exactly zero weight. As scale controls, the same patches were also scored with Wimley–White whole-residue weights and scale-free apolar (carbon plus sulfur) surface area; measurement reproducibility was estimated from the two crystallographically independent dimers in the asymmetric unit of PDB 5KR2, which differ by 24.6 Å² (about 6%), so differences below approximately 25 Å² were treated as not interpretable. For the variant analysis in Table 3, single substitutions were introduced in both protomers of the closed (5T84), semi-open (1HHP), and MD wide-open coordinates with PDBFixer 1.12, rebuilding each mutant side chain and locally minimizing with all original heavy atoms position-restrained (OpenMM 8.6), before recalculating the hydrophobic-weighted flap-tip SASA with the same protocol.

Structures were superposed by Kabsch alignment [55] on core Cα atoms (residues 1–42 and 59–99 of both chains) onto 1HHP, with the flap region excluded from the fit so that flap differences are not distributed into the superposition. Core RMSD values relative to 1HHP are 0.83–1.20 Å for the crystallographic structures and 1.69 and 2.09 Å for the two simulation-derived conformations. Three Cα–Cα distances were measured on the same superposed coordinate set: the intramonomer Ile50→Asp25 distance, averaged over the two chains; the inter-tip Ile50–Ile50′ distance; and the interflap Lys55–Lys55′ distance. Because 5B18 carries substitutions at five of the six hydrophobically weighted positions (M46I, I47V, I50V, F53L, and I54V), a wild-type-weight control value (wild-type weights substituted at the mutated positions; 566 Å² versus 720 Å² for the deposited sequence) is reported in the Supporting Information; the value plotted in Figure 2 is that of the deposited sequence. Supplementary Methods and Tables S1 and S2 provide full structure preparation, altloc handling, and per-residue values.

### Previously published EPR, DEER, and DLS datasets

The CW EPR, DEER, and DLS results discussed here were acquired and published previously by this laboratory and are cited rather than reproduced. [12,31,34,56] Full experimental details for those measurements are given in the original publications and summarized in Supplementary Methods.

## 5. Conclusions

¹H–¹⁵N HSQC NMR identifies a discrete, conformationally graded, solvent-exposed hydrophobic surface at the HIV-1 protease flap tips, whose local chemical environment is remodeled by cosolutes small enough to reach it. At a concentration-matched 150 g/L, each of the three cosolutes produces a distinct signature. Ficoll 400 broadly attenuates resonance intensity, consistent with excluded volume and an increased rotational correlation time, with minimal residue-specific perturbation. PEG 8000 produces the largest chemical-shift perturbations, with a flap-enriched component among solvent-exposed hydrophobic residues within a broader multisite response, together with the most severe loss of resonances. Sucrose produces small residue-dependent shifts with little resonance loss and should not be treated as a spectroscopically neutral osmolyte in this system. Because hydrophobic exposure of this patch increases across the closed-to-wide-open series, its availability for intermolecular contact is conformationally gated, yielding the testable prediction that perturbations favoring open flap ensembles — drug-resistance mutations, subtype polymorphism, or reduced pH — should increase it. These residue-level assignments also provide the mechanistic insight that earlier CW EPR measurements at K55C could not: those spectra report local flap-surface chemistry, not the backbone rearrangements resolved by DEER, and the cosolutes that perturb them do so without shifting the flap conformational equilibrium. However, establishing this surface as a self-association interface requires evidence obtained in the absence of the crowder, since PEG 8000 both produces a response consistent with direct patch engagement and promotes association through depletion. Because HIV-1 PR is itself sequestered within nucleocapsid–genomic RNA condensates during virion maturation, where phase separation enhances its catalytic turnover,[20,59] the conformationally gated flap-tip patch identified here provides a candidate interaction surface through which the enzyme may partition into, and be regulated within, such ribonucleoprotein condensates.

## Supporting information

Supplementary Information for Manuscript

## Supplementary Materials

Supplementary Methods (protein expression and purification; spin labeling; HSQC acquisition and peak tracking; structure preparation and altloc handling; SASA and distance calculations); Contributions to SASA in flap orientations per residue. Figures S2 and S3, ¹H– ¹⁵N HSQC titrations for PEG 8000, Ficoll 400, and sucrose; Figure S4, flap-tip hydrophobicity of the two simulation-derived flap conformations; Figure S5, cosolute series overview (tracked-feature counts, median offset-corrected and raw CSPs, and residue-level maps for sucrose and Ficoll 400); Table S1, structures analyzed with hydrophobic-weighted flap-tip SASA (including Wimley–White and apolar control values), core RMSD, and flap distances; Table S2, per-residue flap-tip SASA for all conformations analyzed; Table S3, residue hydrophobicity weights; Table S4, spectrum inventory and per-spectrum offsets; Table S5, per-resonance cosolute CSPs, relative intensities, and tracking status; Table S6, cosolute group summary statistics; Table S7, flap-versus-outside statistical tests; machine-readable CSV files for Tables S1–S7 and a spreadsheet workbook of Tables S2 and S5.

## Author Contributions

Mandy E. Blackburn prepared the protein samples and collected the NMR data. Gail E. Fanucci performed the solvent-accessible surface area (SASA) evaluations and NMR chemical shift analysis, and wrote the manuscript. All authors have read and agreed to the published version of the manuscript.

Funding: The experimental data reported here were supported by NSF MCB-0746533 (G.E.F.). A portion of this work was performed in the McKnight Brain Institute at the National High Magnetic Field Laboratory’s AMRIS Facility, which is supported by National Science Foundation Cooperative Agreement DMR-0084173 and the State of Florida. G.E.F. performed the solvent-accessible surface area analysis; institutional software licenses and subscriptions were used, and support from the University of Florida Center for Macromolecular Engineering is acknowledged.

## Data Availability Statement

The processed HSQC spectra, residue-level peak-position and intensity tables, and the analysis scripts supporting the conclusions of this article are available from the corresponding author upon reasonable request.

## Acknowledgments

The authors acknowledge using Perplexity, an AI assistant, to develop and execute Python scripts for structural analysis, including solvent-accessible surface area (SASA) calculations, and to prepare associated tables and figures. The authors reviewed the computational methods, outputs, and interpretations and take responsibility for the reported results. Grammarly Pro was utilized to check grammar and language usage.

Notes: The authors declare no competing financial interests.

## ASSOCIATED CONTENT

Supporting Information. Supplementary Methods (protein expression, purification, and spin labeling; structure selection and coordinate preparation; hydrophobic-weighted flap-tip SASA definition and sequence controls; superposition and flap geometry; processing and analysis of the cosolute HSQC titrations), Supporting Figures S1–S4 (HSQC titration overlays for PEG 8000, Ficoll 400, and sucrose; simulation-derived flap conformations; cosolute series overview), and Supporting Tables S1–S7 (flap-tip hydrophobic exposure and flap geometry; per-residue SASA values; cosolute titration tracking, chemical-shift perturbations, and relative intensities). The Supporting Information is available free of charge at https://pubs.acs.org.

