## Supplementary Information for Manuscript for "A Conformationally Gated Hydrophobic Patch in HIV-1 Protease Flaps: Implications for Condensate-Like Assembly": bioRxiv Supplemental File (SI).pdf


#### S1. Supplementary Methods

##### S1.1 Protein expression, purification, and spin labeling

The NMR construct is subtype B HIV-1 PR with the catalytic-inactivating substitution D25N and the stabilizing mutations Q7K, L33I, L63I, C67A, and C95A (D25N/Q7K/L33I/L63I/C67A/C95A), expressed in Escherichia coli from a codon-optimized gene, isolated from inclusion bodies, purified under denaturing conditions, and refolded by rapid dilution into acidic buffer followed by buffer exchange into sodium acetate. Uniform $^{15}N$ labeling for the HSQC experiments followed the expression and labeling protocols of Huang et al. (J. Biol. Chem. 2014, 289, 17203–17214; Biomol. NMR Assign. 2013, 7, 199–202), using the same medium, induction conditions, and isotope source as in those studies. NMR protein concentrations are reported on a monomer basis (125 µM monomer corresponds to 62.5 µM dimer); EPR and DEER concentrations from this laboratory are reported on a dimer basis.

The EPR and DEER datasets referenced for comparison used the related D25N/Q7K/L33I/L63I/K55C/C67A/C95A construct, carrying a unique cysteine at position 55 for site-directed spin labeling. Expression, purification, labeling with MTSL/IASL/MSL, and removal of free label followed the established protocols of Galiano et al. (J. Phys. Chem. B 2009, 113, 1673–1680) and Huang et al. (J. Phys. Chem. B 2012, 116, 14235–14244). CW EPR and DEER parameters are given in the original publications and summarized in Galiano et al., J. Phys. Chem. B 2009, 113, 1673–1680.

##### S1.2 Structure selection and coordinate preparation

Six inhibitor-free crystal structures spanning the flap-opening range were selected, together with two conformations taken from molecular dynamics simulation.

| Structure | Conformational state | Method | Resolution (Å) | Chains in ASU | Construct |
|---|---|---|---|---|---|
| 5T84 | closed, apo | X-ray | 1.65 | 2 | Q7K/D25N/L33I/L63P/C67A/C95A (this laboratory) |
| 3IXO | closed, apo | X-ray | 1.70 | 2 | HIV-1 subtype A, wild-type sequence |
| 1HHP | semi-open, apo | X-ray | 2.70 | 1 | HIV-1 isolate BRU |
| 5B18 | curled/tucked, apo | X-ray | 1.80 | 4 | darunavir-resistant variant |
| MD curled/tucked | curled/tucked | MD | — | 2 | wild-type sequence |
| 3UF3 | open, apo | X-ray | 1.63 | 2 | PR20 multidrug-resistant clinical isolate |
| 1TW7 | wide-open, apo | X-ray | 1.30 | 2 | multidrug-resistant variant |
| MD wide-open | wide-open | MD | — | 2 | wild-type sequence |

None of the six crystal structures contains a bound active-site inhibitor. 3UF3 contains a single yttrium ion from the crystallization condition; 5B18 and 1TW7 contain only crystallization additives. We removed all heteroatoms, waters, ions, and alternate conformers before analysis; we retained only the first alternate conformer, and we did not add hydrogens.

**The closed endpoint is an apo structure determined in this laboratory.** 5T84 (Liu, Norell, Mahon, Poole, McKenna and Fanucci; deposited 6 September 2016, released 20 September 2017) is an inhibitor-free subtype B protease that crystallizes with the flaps closed, an effect attributable to the single L63P substitution. Its use here is significant for two reasons. First, the series's closed endpoint is not an inhibitor complex, so the inhibitor-free protease spans the full range of flap-tip hydrophobic exposure reported below, and the gradient cannot be attributed to ligand binding. Second, the crystallographic construct is Q7K/D25N/L33I/L63P/C67A/C95A, which differs from the NMR and EPR construct used in this work (Q7K/D25N/L33I/L63I/C67A/C95A) at a single position, residue 63, located outside the flap and outside the 43–58 summation window. The closed reference structure and the solution samples therefore share essentially the same sequence background.

**An independent published control on the closed endpoint.** 3IXO is the inhibitor-free HIV-1 subtype A protease of Robbins and co-workers, refined at 1.70 Å in hexagonal space group $P6_1$, in which the flaps were found in the closed position despite the absence of any active-site ligand (Robbins, A. H.; Coman, R. M.; Bracho-Sanchez, E.; Fernandez, M. A.; Gilliland, C. T.; Li, M.; Agbandje-McKenna, M.; Wlodawer, A.; Dunn, B. M.; McKenna, R. *Acta Crystallogr. D* **2010**, *66*, 233–242, DOI 10.1107/S0907444909054298; https://pmc.ncbi.nlm.nih.gov/articles/PMC2827345/). It is included here as a fully published, externally determined control on the closed endpoint of the series. Within the 43–58 summation window, it carries a single substitution relative to wild-type subtype B, R57K; both arginine and lysine have negative Kyte–Doolittle values and therefore zero weight, so the weighted window is sequence-equivalent to wild type, and the wild-type-weight control returns the measured value unchanged (Table S1).

The two closed structures agree to within 0.5 % on the summed metric — 411.0 $Å^2$ for 5T84 and 408.9 $Å^2$ for 3IXO — and to within 0.3 Å on all three flap distances (Ile50–Ile50′ 6.05 vs 5.91 Å; Lys55–Lys55′ 22.40 vs 22.11 Å; mean flap-tip-to-Asp25 13.88 vs 14.16 Å). These structures come from different HIV-1 subtypes, were determined by different laboratories, belong to different space groups (orthorhombic $P2_12_12_1$ for 5T84, hexagonal $P6_1$ for 3IXO), and were deposited seven years apart. The agreement in the summed metric therefore does not reflect shared sequence, shared crystal packing, or shared refinement history.

The agreement holds for the sum and not residue by residue. Individual weighted contributions differ by up to 10.5 $Å^2$ between the two structures (Ile54 of chain A: 25.8 $Å^2$ in 5T84 vs 15.3 $Å^2$ in 3IXO; Met46 of chain B: 49.6 vs 39.3 $Å^2$; Ile50 of chain B: 19.9 vs 28.0 $Å^2$), reflecting side-chain rotamer and lattice-contact differences at 1.65–1.70 Å resolution. The summed window is the robust quantity; per-residue values in Table S2 should not be over-interpreted.

**Coordinate preparation. 1HHP is deposited as a single chain with the biological dimer generated by crystallographic symmetry; the dimer was reconstructed by applying the deposited BIOMT transformation before analysis. The resulting dimer is exactly symmetric, which serves as an internal check on the reconstruction: the two protomers give identical distances to the second decimal place (Table S1). 5B18 contains two independent dimers in the asymmetric unit; chains A and B were used. The MD coordinates are described in Hornak, V.; Okur, A.; Rizzo, R. C.; Simmerling, C. HIV-1 Protease Flaps Spontaneously Open and Reclose in Molecular Dynamics Simulations. Proc. Natl. Acad. Sci. U.S.A. 2006, 103, 915–920; the MD wide-open coordinates are not publicly deposited.**

#### S1.3 Hydrophobic-weighted flap-tip solvent-accessible surface area

**Definition.** Per-residue solvent-accessible surface area was computed with FreeSASA (Python bindings v2.2.1) using the default Lee–Richards algorithm, a probe radius of 1.4 Å, 20 integration slices, and the default ProtOr atomic radii. Each residue's total SASA was then weighted by its hydrophobicity on the Kyte–Doolittle scale, rectified at zero and normalized to the maximum value on that scale:

$$w_i = \max(KD_i, 0) / 4.5$$

and summed over residues 43–58 in both protomers:

$$\text{SASA\_hyd} = \Sigma_i \, w_i \cdot \text{SASA}_i \quad \text{(residues 43–58, chains A and B)}$$

The rectification at zero means that polar and charged residues contribute nothing, so the metric reports only the exposed hydrophobic component of the flap-tip surface and is not a total surface area. Normalization by 4.5 sets isoleucine, the most hydrophobic residue on this scale, to unit weight, so the quantity has units of $Å^2$ and can be read as an isoleucine-equivalent exposed hydrophobic area.

**Which positions contribute. Of the sixteen positions in the 43–58 window, only six carry nonzero weight in the subtype B wild-type sequence:**

| Position | Residue | Kyte–Doolittle | Weight w |
| --- | --- | --- | --- |
| 46 | Met | +1.9 | 0.422 |
| 47 | Ile | +4.5 | 1.000 |
| 50 | Ile | +4.5 | 1.000 |
| 53 | Phe | +2.8 | 0.622 |
| 54 | Ile | +4.5 | 1.000 |
| 56 | Val | +4.2 | 0.933 |

The remaining ten positions (Lys43, Pro44, Lys45, Gly48, Gly49, Gly51, Gly52, Lys55, Arg57, Gln58) have negative or zero rectified weight and contribute nothing. Lys55, the spin-label attachment site, has a Kyte–Doolittle value of −3.9 and therefore contributes exactly zero to this metric. Consequently, the spin-label report and the hydrophobic-surface metric are independent observables at the same locus rather than two measures of the same residues. The complete weight assignment for all sixteen positions is given in Table S3.

#### S1.4 Superposition and flap geometry

Each structure was superposed onto the 1HHP dimer by Kabsch least-squares fitting of Cα atoms of the protein core only — residues 1–42 and 59–99 of both chains, with the flap region 43–58 excluded from the fit so that flap displacement is measured rather than absorbed into the alignment. After superposition, core Cα RMSD to 1HHP ranges from 0.83 to 1.10 Å for the crystal structures and 1.69 and 2.09 Å for the two MD conformations, confirming that the core scaffold is conserved across the series and that the measured differences arise from the flaps.

Three Cα–Cα distances were measured in the common 1HHP frame: the flap-tip separation (residue 50 to residue 50′), the spin-label site separation (Lys55 to Lys55′), and the flap-tip to catalytic-aspartate distance (residue 50 to Asp25 within each protomer, reported per chain and as the mean of the two).

**Flap asymmetry.** The two protomers are equivalent in 1HHP by construction and near-equivalent in 5T84 and 1TW7 (differences of 0.33 and 0.03 Å in the 50–25 distance). The remaining structures are markedly asymmetric: 2.85 Å in 5B18, 2.97 Å in MD wide-open, and 6.77 Å in the MD curled/tucked conformation, in which one flap is tucked well below its partner. Chain-averaged values conceal this and are reported alongside per-chain values for that reason.

#### S1.5 Sequence controls on the SASA metric

Three of the six crystal structures are drug-resistant variants and carry substitutions inside the 43–58 window, in several cases at positions that carry nonzero hydrophobic weight:

| Structure | Substitutions within 43–58 | At weighted positions |
| --- | --- | --- |
| 5T84 | none | none (matches NMR construct) |
| 3IXO | R57K | none (both residues carry zero weight) |
| 1HHP | none | none |
| 5B18 | M46I, I47V, I50V, F53L, I54V, Q58E | five of six |
| 3UF3 | I47V, I54L, Q58E | two of six |
| 1TW7 | M46L, I54V | two of six |
| MD curled/tucked, MD wide-open | none | none |

Because these substitutions change both the side-chain volume and the Kyte–Doolittle weight at the summed positions, the metric confounds sequence with conformation for these three structures. Two controls bound the effect.

**Fixed-weight control.** Recomputing the sum with the wild-type subtype B weight assigned at every position, so that only the geometric surface area varies, changes 5B18 from 720.4 to 566.4 $Å^2$ (−21.4%), 1TW7 from 850.0 to 768.8 $Å^2$ (−9.6%), and 3UF3 from 769.5 to 794.5 $Å^2$ (+3.2%). The five sequence-clean structures are unchanged by construction. The substitutions therefore inflate the apparent exposure of 5B18 substantially and of 1TW7 modestly.

**Sequence-matched subset. Restricting the comparison to the five structures carrying no substitution at any weighted position gives 3IXO 408.9 ≈ 5T84 411.0 → 1HHP 624.7 → MD curled/tucked 668.0 → MD wide-open 1048.7 $Å^2$. The increase in flap-tip hydrophobic exposure with flap opening is preserved across the full 2.6-fold range with sequence held constant, so the trend does not depend on the drug-resistant structures. All five members of this subset carry the wild-type residue at every weighted position; the two closed members agree to 0.5 % despite belonging to different subtypes and space groups, and one of them is in the same construct background as the solution samples, so the sequence-matched series is directly comparable to the NMR and EPR measurements reported here.**

The reported values in Table S1 are the as-is values, calculated on the actual deposited sequences, since these represent the surface each structure actually presents. The controls above are provided so that the sequence contribution can be separated from the conformational one.

#### S1.6 Reproducibility of the SASA calculation

All structural values were regenerated from coordinate files on 10 September 2026; the calculation is fully reproducible from the scripts and structure files deposited with this SI (section S4). Software: FreeSASA 2.2.1 (Python bindings), NumPy, Python 3. Structural figures were rendered in PyMOL.

#### S1.7 Processing and analysis of the cosolute HSQC titrations

**Data provenance.** The titration comprises 18 unbound (apo) spectra: PEG 8000 and Ficoll 400 series at 50–300 g/L in 50 g/L steps and a sucrose series at 50–250 g/L, all collected 16 April–5 May 2009 on a Bruker Avance II 600 MHz spectrometer with a 5 mm cryogenic probe, plus the solute-free reference. The processed data are ACD/Labs 2DNMR ASCII full matrices (2048 × 512, RR/RI/IR/II), described previously only in the doctoral dissertation of M. E. Blackburn. Four inhibitor-bound (IDV) spectra exist in the same archive but are outside the scope of this manuscript. Inhibitor-bound and unbound spectra are never mixed in any comparison reported here.

**Reference features. The D25N assignments were transferred to the solute-free spectrum, giving 86 resolved backbone-amide features. Seven pairs of resonances that overlap in the reference spectrum or merge as lines broaden were each treated as one composite feature, counted once in every analysis: L5/V11, K7/D30, R8/E21, K14/I62, L24/E65, K45/I50, and G78/R87. The composite treatment follows the K45/I50 precedent; the behavior of a composite cannot be assigned uniquely to either member.**

**Referencing.** $^{1}H$ chemical shifts were referenced to DSS. The $^{15}N$ dimension was not independently referenced (confirmed by M. E. Blackburn, October 2026). All 22 exported matrices share the same axis calibration ($^{1}H$ center 4.968129 ppm; $^{15}N$ center 117.00218 ppm; SF 600.232849 / 60.827892 MHz), so chemical-shift changes within each titration are measured in a single, lock-defined frame. Absolute $^{15}N$ shifts follow the spectrometer's default calibration and are not directly comparable with IUPAC-referenced values; no conclusion of this work depends on absolute shifts.

**Peak tracking. Each feature was tracked sequentially up each concentration series. At each step the local maximum nearest the previous position ($^{15}N$ distance weighted 1/5) was refined to sub-point precision. Noise (σ) was estimated per spectrum as 1.4826 × median absolute deviation of the signal-free $^{1}H$ region −1.4 to 1.5 ppm. A**

**feature was scored as tracked if its height was $\geq 5\sigma$ and the maximum was not closer to another assigned feature. Once lost, a feature was reacquired only at $\geq 8\sigma$ (5–8$\sigma$ peaks are flagged low-confidence in Table S5). Positional steps between consecutive concentrations were capped at 0.03 ppm (0.025 ppm for 5–8$\sigma$ peaks). Untracked features are reported as such and are not classified as exchange broadening.**

**Uniform spectral offset. In the PEG 8000 and sucrose series, every resonance in a given spectrum shared a common displacement that grew with cosolute concentration; Ficoll 400 showed essentially none (Table S4). Because no spectrum was individually re-referenced, this displacement reflects a cosolute-dependent change in the amide environment or in the lock-solvent resonance rather than differential referencing. Its $^{1}H$ and $^{15}N$ components differ in magnitude and, for PEG 8000, in sign (PEG 200 g/L: +0.029 ppm $^{1}H$, −0.067 ppm $^{15}N$), so a lock shift alone does not account for it. The per-spectrum median $\Delta\delta^{1}H$ and $\Delta\delta^{15}N$ of tracked features were subtracted before residue-specific CSPs were computed. This correction would also remove any genuine chemical shift shared equally by all residues; the offset-corrected values are therefore conservative for residue-specific effects.**

**Intensities. Spectra differ in transient number (ExpCount 4–32) and in processing scale: noise at fixed ExpCount varies between spectra, so absolute intensity ratios between spectra cannot be recovered without the acquisition parameters. Intensity is therefore reported only within each spectrum: a feature's signal-to-noise ratio relative to its own reference signal-to-noise, divided by the median of that ratio over all tracked features in the same spectrum (within-spectrum relative intensity; 1.0 = median tracked feature of that spectrum). Group comparisons based on this quantity are scale-invariant.**

**Combined CSP and thresholds.** $\Delta\delta = [(\Delta\delta_H^2 + (\Delta\delta_N/5)^2)/2]^{1/2}$, the weighting used by Crowley and co-workers for cytochrome *c*. Residues were considered significantly perturbed when the offset-corrected $\Delta\delta$ exceeded the mean + 3 SD of the Ficoll 400 distribution at the same concentration (0.0155 ppm at 150 g/L; 80 tracked features).

**Statistics.** Flap (43–58) versus outside-flap comparisons use two-sided Mann–Whitney tests (CSP, relative intensity) and Fisher's exact tests (tracked fraction). Tests are descriptive and are not corrected for multiple comparisons.

**Quality-control history.** A manual spot-check of ~45 residue–series pairs with zoomed contour panels (29 September 2026) established the composite, step-limit, and reacquisition rules above and withdrew three tracking calls from the first pass (Q2 at Ficoll 150 was a noise maximum; T31 did not legitimately reappear at Ficoll 200; the peak previously assigned to D30 at PEG 150 belongs to the K7/D30 composite). The 50 g/L sucrose spectrum has only 89 t1 points; its $^{15}N$ resolution is accordingly poor, and the I66/V75 merge in that spectrum is correctly rejected.

#### S1.7 Static structural analysis of non-flap PEG-responsive sites

#### Coordinate survey and scope

The static coordinate survey included ten crystallographic entries (5T84, 3IXO, 1HHP, 2R8N, 3U71, 4NPU, 5B18, 5T2E, 3UF3, and 1TW7) and two simulation-derived conformers (MDCURL and MDWO). The MD conformers were individual snapshots rather than trajectory averages. The three-state displacement comparison used 5T84, 1HHP, and MDWO.

#### Coordinate preparation

In the recovered three-state analysis script, protein ATOM records with blank or A alternate-location identifiers were retained, hydrogens were excluded, the first two encountered chains were relabeled A and B, and residue numbers greater than 100 were reduced by 100. These operations were applied to pre-existing coordinate files.

#### Solvent accessibility

We calculated solvent-accessible surface area with FreeSASA on the prepared dimer coordinates. We obtained backbone-nitrogen SASA from the atom-specific area of the atom named N at positions 71 and 97. Side-chain SASA at positions 70, 71, 72, and 97 is reported separately from backbone-N SASA and without hydrophobicity weighting. Table S8A retains the chain-resolved values where recorded.

For the three-state comparison, 5T84 and MDWO were superposed onto semi-open 1HHP by Kabsch least-squares fitting of corresponding Cα atoms in residues 1–42 and 59–99 of both chains. We included only corresponding atoms present in both coordinate sets. After superposition, we calculated residue displacement as the Euclidean distance between corresponding Cα positions and averaged it over the two chains. Regional displacement was calculated as the arithmetic mean of these distances over residues 43–58 in both chains, not as a regional RMSD. Positions 71 and 97 are included in the core fit, whereas the flap region is excluded; the displacement comparison therefore depends on this alignment convention.

### S2. Supporting Figures

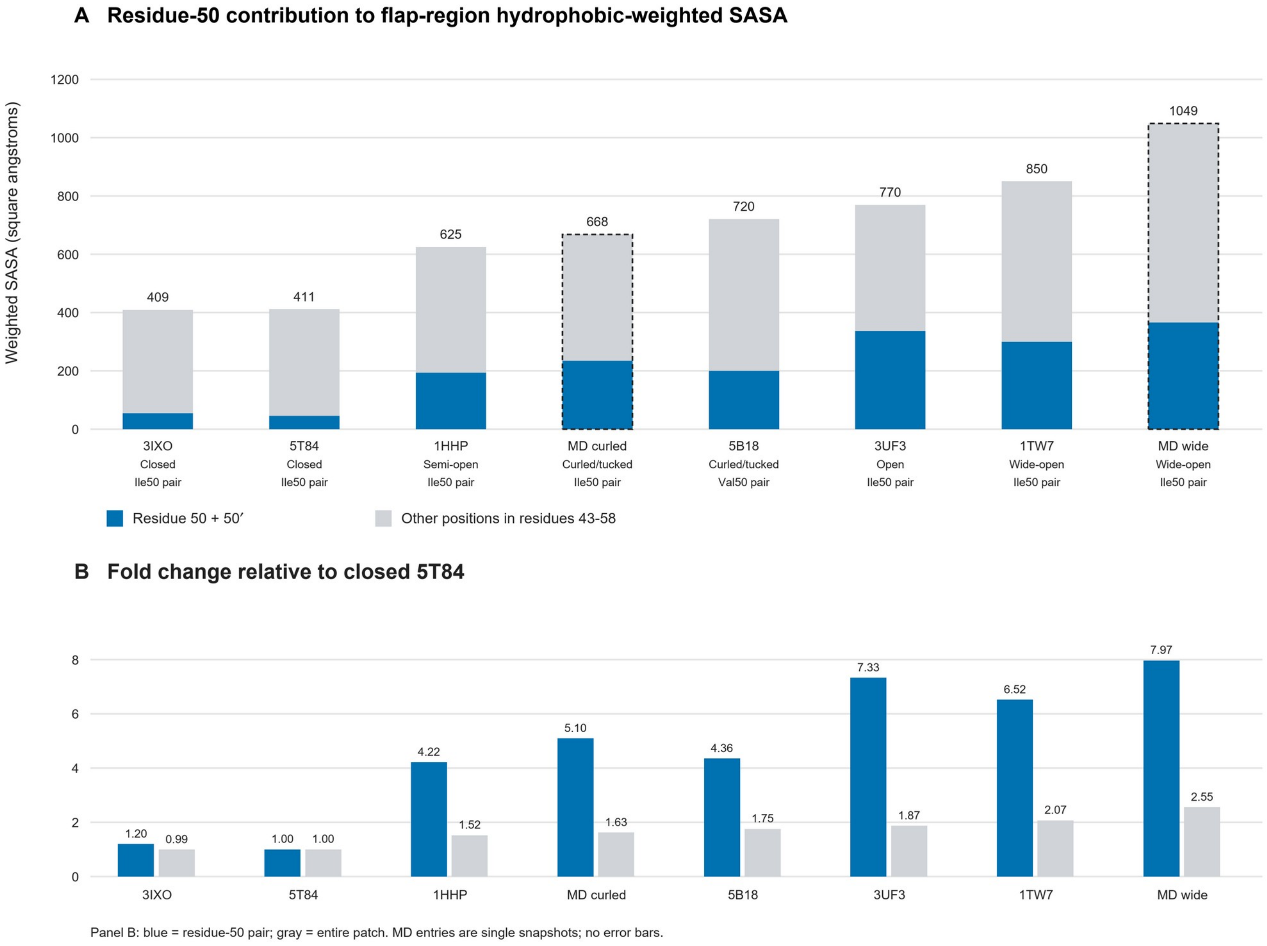


**Figure S1. Contribution of the residue-50 pair to flap-region hydrophobic exposure.** (A) Hydrophobic-weighted SASA summed over residues 43–58 of both protomers, partitioned into residue 50/50′ (blue) and all other positions (gray). Dashed outlines identify simulation snapshots. (B) Fold changes in the residue-50 contribution and the entire patch relative to closed 5T84. Values are from Tables S1A and S1B. Residue 50 is Ile in all entries except 5B18, which contains

Val50/Val50′; values use the deposited sequence and its corresponding hydrophobicity weights. Categories represent distinct structures, not a time series or a strictly monotonic opening coordinate. Deterministic calculations on individual coordinate models are shown without statistical error bars

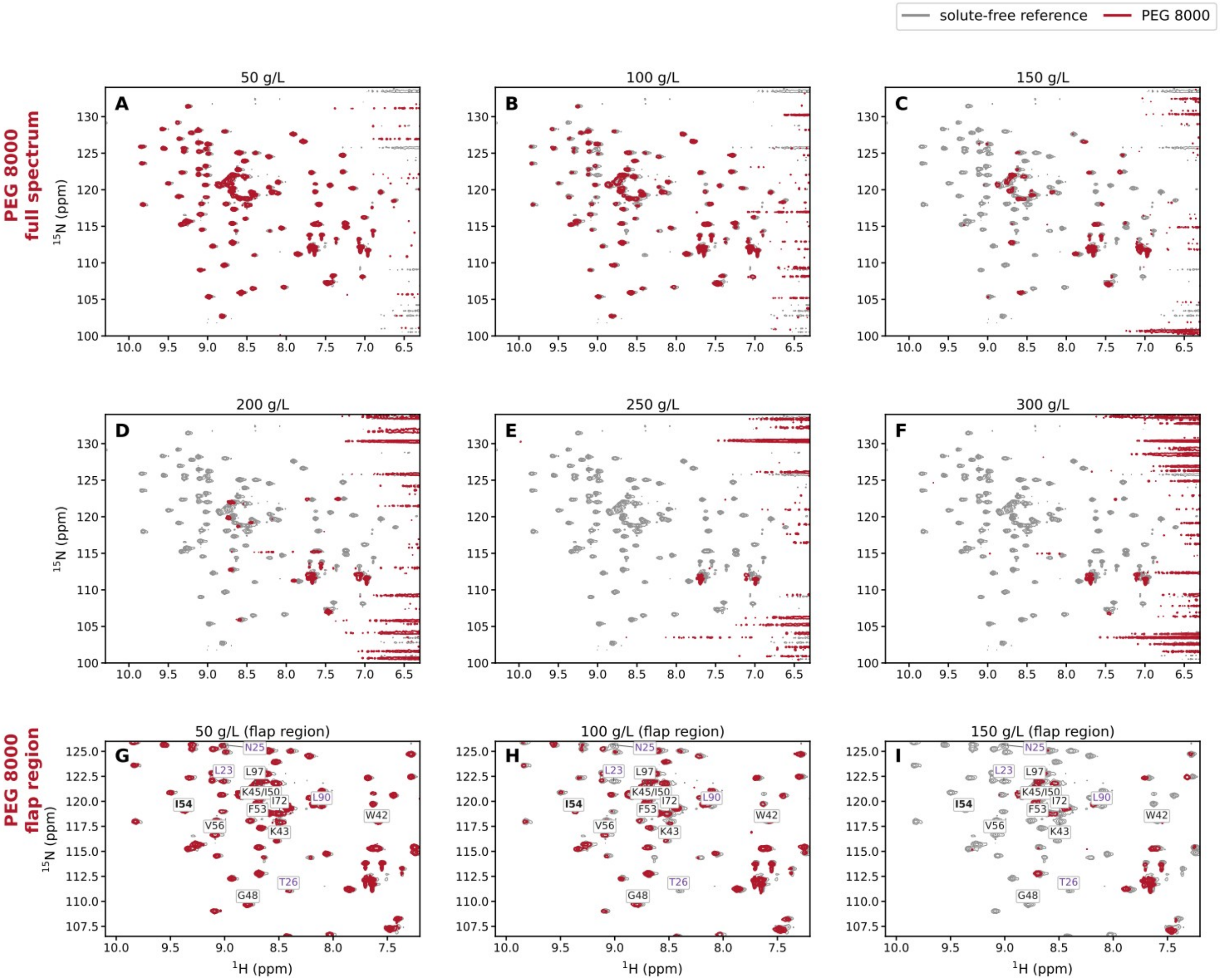


**Figure S2. $^{1}H$–$^{15}N$ HSQC titration overlays of subtype B D25N HIV-1 PR with PEG 8000.** (A–F) Full spectra at 50–300 g/L; in every panel, the solute-free reference spectrum is shown in gray contours and the PEG 8000 spectrum in red, drawn at fixed multiples (5–160) of each spectrum's own noise level, so panels are comparable in signal-to-noise terms and the lowest contour equals the $5\sigma$ tracking threshold of the analysis. (G–I) Flap-region overlays ($^{1}H$ 7.2–10.1 ppm, $^{15}N$ 106.5–126 ppm; the bounding region of the flap resonances, residues 43–58) at 50, 100, and 150 g/L, with assignment labels on the resonances called out in the main text: the flap responders K43, K45/I50 (composite), G48, F53, I54, and V56, the non-flap responders W42, I72, and L97, and — shown in purple, matching the Figure 5 convention — the members of the PEG-lost set L23, N25, T26, and L90 that fall inside the window (K70, A71, and Y59 lie outside it). At 250 and 300 g/L, no backbone amide resonances remain above the $5\sigma$ threshold.

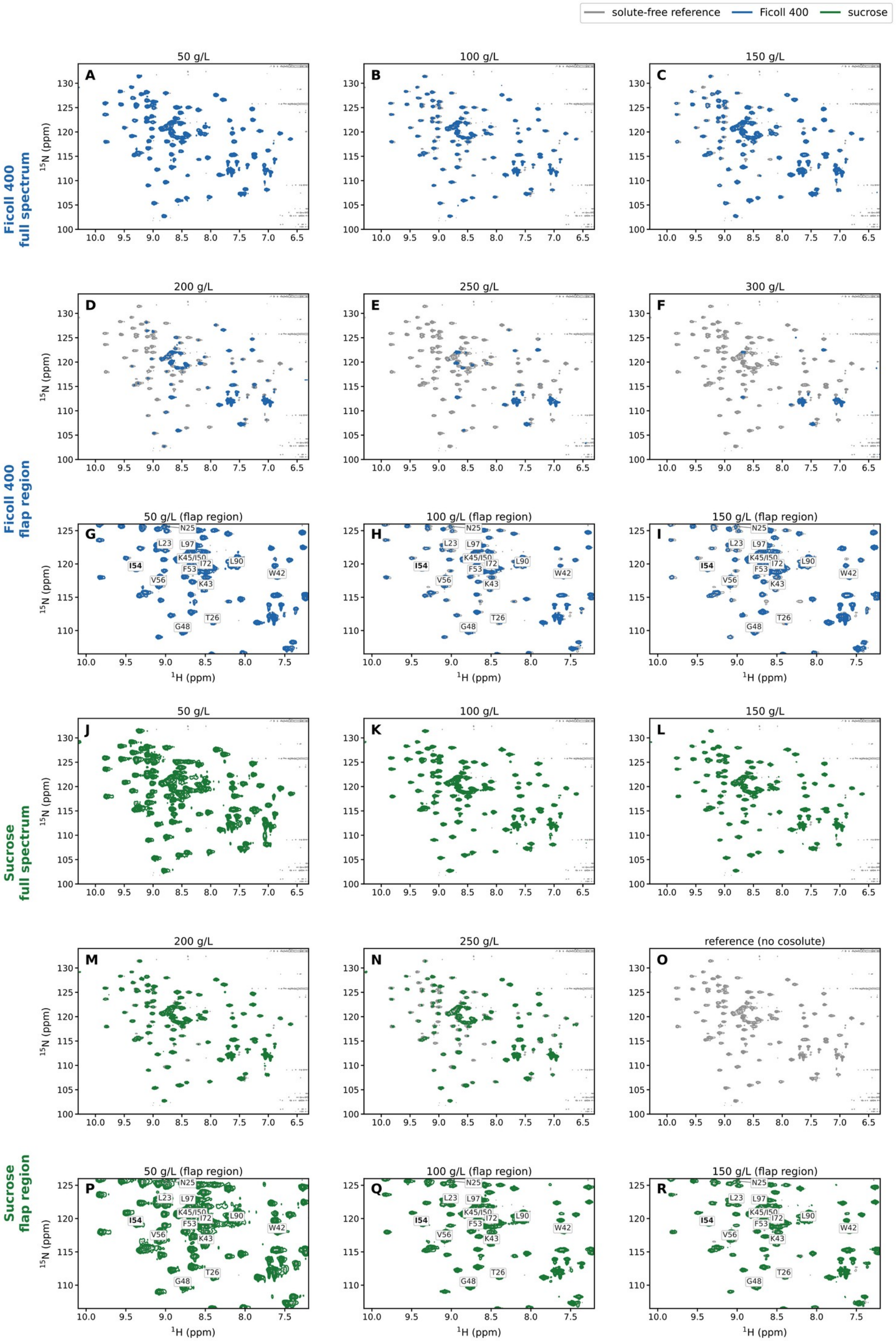



**Figure S3. $^{1}H$–$^{15}N$ HSQC titration overlays with Ficoll 400 (A–I) and sucrose (J–R), plotted as in Figure S1 (Ficoll 400 in blue, sucrose in green).** (A–F) Ficoll 400 full spectra at 50–300 g/L. (G–I) Ficoll 400 flap-region overlays at 50, 100, and 150 g/L, labeled as in Figure S1 (all labels black here; the purple lost-set convention applies only to the PEG series). (J–N) Sucrose full spectra at 50–250 g/L; (O) the solute-free reference spectrum alone. (P–R) Sucrose flap-region overlays at 50, 100, and 150 g/L, labeled as in Figure S1 (all labels black). The 50 g/L sucrose spectrum was acquired with 89 rather than 192 t1 points and has correspondingly poorer $^{15}N$ resolution.

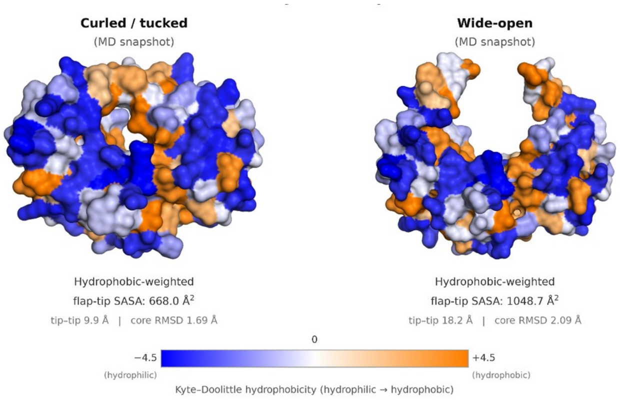


**Figure S4. Flap hydrophobicity of the two simulation-derived flap conformations (MD curled/tucked, hydrophobic-weighted flap-region SASA 668 $Å^2$; MD wide-open, 1049 $Å^2$).** Figures rendered identically to the crystallographic series of the main text. These coordinates are not deposited in the Protein Data Bank.

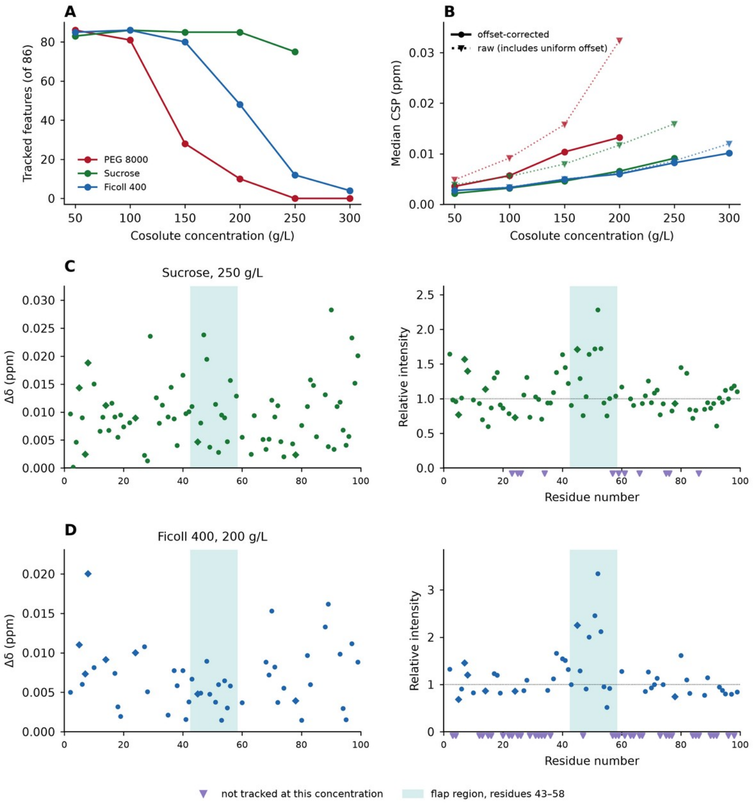


**Figure S5. Cosolute series overview.** (A) Number of tracked features (of 86) versus concentration for PEG 8000 (50–300 g/L), sucrose (50–250 g/L), and Ficoll 400 (50–300 g/L). (B) Median combined CSP versus concentration: offset-corrected (solid) and raw, which includes the uniform per-spectrum offset (dotted). (C) Sucrose at 250 g/L and (D) Ficoll 400 at 200 g/L: offset-corrected Δδ (left) and within-spectrum relative intensity (right) versus residue number. Purple triangles mark features not tracked at that concentration; the shaded band is the flap region (residues 43–58).

### S3. Supporting Tables

**Reporting conventions.** Structural quantities (Tables S1–S3) are deterministic values computed from single coordinate models. They carry no statistical uncertainty, and the number of decimals reflects the calculation rather than the precision of the underlying coordinates; the footnotes to each table state what differences can be interpreted. NMR quantities (Tables S4–S7) are rounded to the precision the spectra support. Chemical-shift quantities are reported to 0.001 ppm and within-spectrum relative intensities to 0.01. The processed matrices have digital resolutions of 0.0064 ppm per point in $^{1}H$ (13.016 ppm over 2048 points) and 0.074 ppm per point in $^{15}N$ (38.0 ppm over 512 points), and peak maxima were refined to sub-point precision by parabolic interpolation (S1.7). The empirical precision of the combined CSP, taken as the standard deviation of offset-corrected $\Delta\delta$ over the 85 features tracked at 50 g/L Ficoll 400, is 0.003 ppm. Medians are reported with interquartile ranges (IQR) where $n \geq 4$. P values are given to two significant figures, or as $P < 0.001$; all tests are two-sided, descriptive, and uncorrected for multiple comparisons. The machine-readable CSV files deposited with this SI retain full calculated precision; rounding was applied for display only.

**Table S1. Flap-tip hydrophobic exposure and flap geometry.** Rows are ordered by hydrophobic-weighted SASA, which spans a 2.6-fold range. Machine-readable form: TableS1_structures_and_measurements.csv.

**Table S1A. Summary measurements.**

| Structure | State | Res. (Å) | SASA_hyd ($Å^2$)[a] | WT-weight control ($Å^2$)[b] | Core RMSD (Å)[c] | 50–50′ (Å)[d] | 55–55′ (Å)[d] | 50–25 A (Å)[d] | 50–25 B (Å)[d] | 50–25 mean (Å)[d] |
|---|---|---|---|---|---|---|---|---|---|---|
| 3IXO | closed, apo | 1.70 | 408.9 | 408.9 | 1.20 | 5.91 | 22.11 | 14.27 | 14.05 | 14.16 |
| 5T84 | closed, apo | 1.65 | 411.0 | 411.0 | 1.04 | 6.05 | 22.40 | 13.72 | 14.05 | 13.88 |
| 1HHP | semi-open, apo | 2.70 | 624.7 | 624.7 | 0.00 | 4.30 | 27.05 | 17.20 | 17.20 | 17.20 |
| MD curled/tucked | MD curled/tucked | — | 668.0 | 668.0 | 1.69 | 9.94 | 21.57 | 12.46 | 19.23 | 15.85 |
| 5B18 | curled/tucked, apo | 1.80 | 720.4 | 566.4 | 1.10 | 8.42 | 28.31 | 14.89 | 12.04 | 13.46 |
| 3UF3 | open, apo | 1.63 | 769.5 | 794.5 | 0.92 | 10.45 | 28.75 | 19.28 | 18.40 | 18.84 |
| 1TW7 | wide-open, apo | 1.30 | 850.0 | 768.8 | 0.83 | 12.25 | 28.63 | 18.85 | 18.82 | 18.83 |
| MD wide-open | MD wide-open | — | 1048.7 | 1048.7 | 2.09 | 18.18 | 36.62 | 25.33 | 28.30 | 26.81 |

[a] $\Sigma\, w_i \cdot SASA_i$ over residues 43–58 of both chains (S1.3), calculated on the deposited sequence and reported to 0.1 $Å^2$. The two independently determined closed structures, 5T84 and 3IXO, differ by 2.1 $Å^2$ (0.5%). This is the best available empirical estimate of structure-to-structure reproducibility, and differences of this size between other structures should not be interpreted.

[b] Recalculated with wild-type subtype B weights at every position (S1.5), so that only geometric surface area varies. Identical to SASA_hyd for the five structures with no substitution at a weighted position.

[c] Cα RMSD to 1HHP after Kabsch superposition on the core (residues 1–42 and 59–99 of both chains; 166 Cα atoms, 165 for 5B18). 1HHP is the reference frame, hence 0.00.

[d] Cα–Cα distances in the common 1HHP frame, reported to 0.01 Å as calculated. Coordinate uncertainty at 1.30–2.70 Å resolution is typically a few tenths of an ångström, so distance differences below that level, including the small chain asymmetries of 5T84 and 1TW7, are not interpretable as structural differences. The identical 1HHP chain values are a consequence of the symmetry-generated dimer.

MD entries are single simulation snapshots; resolution does not apply and they have no crystallographic coordinate error.

**Table S1B. Contribution of residue 50 to SASA_hyd.** Ile50 and Ile50′ dominate the variation: their weighted contribution rises from 46.0 $Å^2$ in 5T84 (55.1 $Å^2$ in 3IXO) to 194.1 $Å^2$ in 1HHP and 366.4 $Å^2$ in the MD wide-open conformation, a nearly eight-fold increase that accounts for most of the total change across the series.

| Structure | Residue 50 | Chain A ($Å^2$) | Chain B ($Å^2$) | Sum ($Å^2$) |
|---|---|---|---|---|
| 3IXO | Ile | 27.1 | 28.0 | 55.1 |
| 5T84 | Ile | 26.2 | 19.9 | 46.0 |
| 1HHP | Ile | 97.1 | 97.1 | 194.1 |
| MD curled/tucked | Ile | 116.0 | 118.6 | 234.5 |
| 5B18 | Val | 89.8 | 110.7 | 200.4 |
| 3UF3 | Ile | 181.9 | 155.2 | 337.1 |
| 1TW7 | Ile | 150.0 | 150.1 | 300.0 |
| MD wide-open | Ile | 177.9 | 188.5 | 366.4 |

Weighted SASA (w·SASA) to 0.1 $Å^2$. Sums were calculated before rounding. In 5B18, residue 50 is Val ($w = 0.933$), so part of its difference from the other structures reflects sequence rather than conformation (S1.5).

| Type | Coordinate sets |
|---|---|
| *Crystallographic—10 entries* | 5T84, 3IXO, 1HHP, 2R8N, 3U71, 4NPU, 5B18, 5T2E, 3UF3, 1TW7 |
| *Simulation-derived—2 entries* | MDCURL, curled/tucked conformer; MDWO, Hornak wide-open conformer |

**Table S2. Per-residue total SASA for the flap-tip window (residues 43–58).** Total (unweighted) SASA of each residue in each chain, in $Å^2$. The complete table, which also lists residue type, Kyte–Doolittle value, weight, and weighted SASA for every residue in every structure, is provided as TableS2_per_residue_SASA.csv and as sheet S2 of the accompanying workbook.

| Position | Chain | 3IXO | 5T84 | 1HHP | MD curled/tucked | 5B18 | 3UF3 | 1TW7 | MD wide-open |
|---|---|---|---|---|---|---|---|---|---|
| K43 | A | 123.2 | 125.9 | 66.2 | 147.8 | 112.9 | 90.1 | 108.7 | 129.8 |
| | B | 120.7 | 119.0 | 66.2 | 156.4 | 102.5 | 107.8 | 115.2 | 147.3 |
| P44 | A | 106.4 | 100.7 | 88.6 | 107.4 | 99.9 | 89.5 | 86.5 | 81.1 |
| | B | 87.3 | 82.9 | 88.6 | 85.0 | 85.5 | 69.5 | 84.9 | 84.1 |
| K45 | A | 76.9 | 72.3 | 75.8 | 111.5 | 82.6 | 68.4 | 69.8 | 86.7 |
| | B | 87.0 | 76.3 | 75.8 | 69.7 | 89.8 | 66.0 | 68.8 | 160.2 |
| M46 | A | 126.9 | 110.2 | 91.9 | 123.9 | 93.5 (I) | 101.9 | 107.2 (L) | 136.9 |
| | B | 93.0 | 117.5 | 91.9 | 116.2 | 98.2 (I) | 105.9 | 107.2 (L) | 108.5 |
| I47 | A | 16.1 | 17.0 | 32.1 | 42.3 | 22.2 (V) | 29.8 (V) | 35.3 | 98.8 |
| | B | 19.1 | 18.0 | 32.1 | 44.9 | 14.8 (V) | 24.2 (V) | 35.3 | 87.7 |
| G48 | A | 43.3 | 48.4 | 42.3 | 20.1 | 48.4 | 71.6 | 72.3 | 62.5 |
| | B | 64.2 | 38.8 | 42.3 | 14.4 | 44.8 | 73.8 | 73.1 | 55.0 |
| G49 | A | 45.2 | 15.3 | 23.4 | 35.3 | 43.5 | 34.8 | 24.3 | 53.0 |
| | B | 24.1 | 22.4 | 23.4 | 14.5 | 39.5 | 23.9 | 23.4 | 57.4 |
| I50 | A | 27.1 | 26.2 | 97.1 | 116.0 | 96.2 (V) | 181.9 | 150.0 | 177.9 |
| | B | 28.0 | 19.9 | 97.1 | 118.6 | 118.6 (V) | 155.2 | 150.1 | 188.5 |
| G51 | A | 31.8 | 24.5 | 63.7 | 22.6 | 65.6 | 92.1 | 91.3 | 88.4 |
| | B | 22.6 | 31.7 | 63.7 | 81.3 | 53.8 | 92.0 | 91.8 | 93.0 |
| G52 | A | 28.4 | 25.1 | 22.2 | 0.1 | 34.4 | 42.2 | 42.6 | 39.0 |
| | B | 30.1 | 28.1 | 22.2 | 17.7 | 47.8 | 44.3 | 42.9 | 41.0 |
| F53 | A | 156.1 | 149.9 | 134.4 | 83.9 | 142.9 (L) | 142.7 | 128.6 | 170.2 |
| | B | 133.4 | 133.3 | 134.4 | 137.9 | 141.6 (L) | 132.2 | 129.4 | 149.9 |
| I54 | A | 15.3 | 25.8 | 54.2 | 21.8 | 20.3 (V) | 70.0 (L) | 69.2 (V) | 75.8 |
| | B | 18.6 | 23.1 | 54.2 | 69.7 | 28.4 (V) | 67.5 (L) | 69.6 (V) | 94.6 |
| K55 | A | 163.7 | 142.1 | 139.0 | 154.6 | 160.0 | 140.7 | 143.2 | 142.1 |
| | B | 109.1 | 133.8 | 139.0 | 142.9 | 145.2 | 141.8 | 143.2 | 136.2 |
| V56 | A | 8.7 | 7.2 | 7.0 | 6.2 | 5.7 | 2.8 | 4.5 | 13.6 |
| | B | 3.9 | 2.2 | 7.0 | 10.3 | 2.7 | 4.8 | 4.4 | 10.6 |
| R57 | A | 89.5 (K) | 53.4 | 50.2 | 113.7 | 49.2 | 95.3 | 95.2 | 42.5 |
| | B | 55.6 (K) | 53.6 | 50.2 | 49.0 | 51.3 | 100.3 | 91.3 | 41.4 |
| Q58 | A | 33.8 | 37.7 | 33.7 | 25.8 | 23.1 (E) | 27.8 (E) | 26.9 | 28.9 |

| Position | Chain | 3IXO | 5T84 | 1HHP | MD curled/ tucked | 5B18 | 3UF3 | 1TW7 | MD wide-open |
|---|---|---|---|---|---|---|---|---|---|
| | B | 28.7 | 30.2 | 33.7 | 52.4 | 20.6 (E) | 27.1 (E) | 29.8 | 85.9 |

Reported to 0.1 $Å^2$. A residue letter in parentheses marks a position at which the structure differs from wild-type subtype B (see S1.5). Per-residue values depend on side-chain rotamers and lattice contacts and differ by up to 10.5 $Å^2$ (weighted) between the two closed structures; they should not be interpreted individually. The summed window (Table S1A) is the robust quantity.

**Table S3. Kyte–Doolittle weight assignment for the flap-tip window.** The weight $w = \max(KD, 0)/4.5$ for each position in residues 43–58 of wild-type subtype B HIV-1 PR. Only Met46, Ile47, Ile50, Phe53, Ile54, and Val56 carry nonzero weight. File: TableS3_KD_weights.csv.

| Position | Residue (WT subtype B) | Kyte–Doolittle value | Weight w | Contributes |
|---|---|---|---|---|
| 43 | Lys | −3.9 | 0.000 | no |
| 44 | Pro | −1.6 | 0.000 | no |
| 45 | Lys | −3.9 | 0.000 | no |
| 46 | Met | +1.9 | 0.422 | yes |
| 47 | Ile | +4.5 | 1.000 | yes |
| 48 | Gly | −0.4 | 0.000 | no |
| 49 | Gly | −0.4 | 0.000 | no |
| 50 | Ile | +4.5 | 1.000 | yes |
| 51 | Gly | −0.4 | 0.000 | no |
| 52 | Gly | −0.4 | 0.000 | no |
| 53 | Phe | +2.8 | 0.622 | yes |
| 54 | Ile | +4.5 | 1.000 | yes |
| 55 | Lys | −3.9 | 0.000 | no |
| 56 | Val | +4.2 | 0.933 | yes |
| 57 | Arg | −4.5 | 0.000 | no |
| 58 | Gln | −3.5 | 0.000 | no |

Kyte–Doolittle values are the published hydropathy values (one decimal). Weights are shown to three decimals; all calculations used unrounded weights.

**Table S4. Spectrum inventory and uniform per-spectrum offsets.** Acquisition metadata for the solute-free reference and the 17 cosolute spectra, and the uniform displacement removed before residue-specific CSPs were calculated. File: TableS4_spectrum_inventory_and_offsets.csv.

| Series | g/L | Date (2009)[a] | ExpCount[b] | $t_1$ points[c] | Noise σ[d] | Tracked (of 86) | Offset $^{1}H$ (ppm)[e] | Offset $^{15}N$ (ppm)[e] |
|---|---|---|---|---|---|---|---|---|
| None (reference) | 0 | 16 Apr 11:17 | 4 | 192 | $1.5 × 10^4$ | 86 | 0 (def.) | 0 (def.) |
| Ficoll 400 | 50 | 16 Apr 22:01 | 4 | 192 | $2.3 × 10^4$ | 85 | 0.000 | −0.003 |
| Ficoll 400 | 100 | 16 Apr 22:39 | 4 | 192 | $3.0 × 10^4$ | 86 | +0.001 | −0.007 |
| Ficoll 400 | 150 | 17 Apr 00:09 | 16 | 192 | $4.8 × 10^4$ | 80 | +0.001 | −0.008 |
| Ficoll 400 | 200 | 17 Apr 02:52 | 24 | 192 | $3.8 × 10^4$ | 48 | +0.002 | −0.006 |
| Ficoll 400 | 250 | 17 Apr 04:45 | 24 | 192 | $7.5 × 10^4$ | 12 | +0.002[f] | −0.001[f] |
| Ficoll 400 | 300 | 17 Apr 07:09 | 32 | 192 | $4.4 × 10^4$ | 4 | −0.001[f] | −0.016[f] |
| PEG 8000 | 50 | 16 Apr 12:09 | 4 | 192 | $3.1 × 10^4$ | 86 | +0.004 | −0.009 |
| PEG 8000 | 100 | 16 Apr 14:32 | 8 | 192 | $4.6 × 10^4$ | 81 | +0.009 | −0.009 |
| PEG 8000 | 150 | 16 Apr 15:20 | 8 | 192 | $2.2 × 10^4$ | 28 | +0.016 | −0.038 |
| PEG 8000 | 200 | 16 Apr 19:41 | 16 | 192 | $3.3 × 10^4$ | 10 | +0.029[f] | −0.067[f] |
| PEG 8000 | 250 | 16 Apr 21:34 | 24 | 192 | $9.7 × 10^3$ | 0 | — | — |
| PEG 8000 | 300 | 16 Apr 18:23 | 32 | 192 | $2.5 × 10^4$ | 0 | — | — |
| Sucrose | 50 | 04 May 11:39 | 24 | 89 | $9.0 × 10^4$ | 83 | −0.005 | −0.005 |
| Sucrose | 100 | 04 May 15:12 | 16 | 192 | $1.2 × 10^5$ | 86 | −0.006 | −0.010 |
| Sucrose | 150 | 04 May 16:28 | 16 | 192 | $1.2 × 10^5$ | 85 | −0.010 | −0.014 |
| Sucrose | 200 | 05 May 12:36 | 20 | 192 | $1.3 × 10^5$ | 85 | −0.013 | −0.023 |
| Sucrose | 250 | 05 May 10:50 | 16 | 192 | $2.1 × 10^5$ | 75 | −0.018 | −0.030 |

[a] Acquisition date and start time from the processed-file header.

[b] ExpCount as recorded in the ACD/Labs header, taken to be the number of transients [to be confirmed with M. E. Blackburn].

[c] Complex $t_1$ increments acquired. All spectra were acquired with 1024 complex $^{1}H$ points and processed to 2048 × 512 points.

[d] 1.4826 × median absolute deviation of the signal-free $^{1}H$ region (−1.4 to 1.5 ppm), in the arbitrary intensity units of each processed matrix, to two significant figures. Because processing scale differs between spectra, σ is used only to set each spectrum's own detection threshold and is not comparable in absolute terms across spectra. The reference σ is the value used for all reference signal-to-noise ratios.

[e] Median displacement (δ_cosolute − δ_reference) of the tracked features in that spectrum, reported to 0.001 ppm. Because each value is a median over many features, it is better determined than any single peak position. — indicates no tracked features. The reference offsets are zero by definition.

[f] Median of fewer than 15 tracked features; the offset is less well determined and residue-specific values in these spectra should be read with that in mind.

**Table S5. Per-feature tracking, chemical-shift perturbations, and relative intensities.** One row per resolved feature (86 rows; composite features marked), with region (flap 43–58 or outside) and feature type, followed for each of the 17 cosolute spectra by five columns. Provided as TableS5_per_residue_cosolute_CSP.csv (full precision) and as sheet S5 of the accompanying workbook (rounded for display).

| Column | Units | Definition | Reported to |
| --- | --- | --- | --- |
| <series>_<g/L>_tracked | Y or N | Y if the feature passed the tracking criteria of S1.7 (≥ 5σ; reacquisition ≥ 8σ) | — |
| <series>_<g/L>_ddelta_raw | ppm | Combined Δδ before offset correction | 0.001 ppm |
| <series>_<g/L>_ddelta_corr | ppm | Combined Δδ after subtraction of the Table S4 offsets | 0.001 ppm |
| <series>_<g/L>_relint | — | Within-spectrum relative intensity (1.00 = median tracked feature) | 0.01 |
| <series>_<g/L>_lowconf | Y or blank | Y if the feature was tracked at 5–8σ | — |

Untracked features have blank CSP and intensity fields. CSPs use $\Delta\delta = [(\Delta\delta_H^2 + (\Delta\delta_N/5)^2)/2]^{1/2}$. The empirical precision of Δδ is 0.003 ppm (see Reporting conventions); residues are considered significantly perturbed only above the Ficoll 400 mean + 3 SD threshold at the same concentration (0.0115, 0.0103, 0.0155, and 0.0188 ppm at 50, 100, 150, and 200 g/L).

The uncertainty of a relative intensity follows from the signal-to-noise ratios of the feature in the reference and cosolute spectra. At the 5σ tracking threshold the relative uncertainty of a single peak height is about 20%, so differences in relative intensity of less than ~0.2 between weak features (including those flagged low-confidence) should not be interpreted.

**Table S6. Group summaries by cosolute and concentration.** For each spectrum, the number of features tracked, and the median (IQR) of offset-corrected CSP and within-spectrum relative intensity over tracked features, for all features, the flap region (residues 43–58), the outside-flap region, and the hydrophobic and non-hydrophobic flap subsets. File: TableS6_cosolute_group_summary.csv.

| Series | g/L | Group | Tracked (k/n) | Fraction | Median Δδ corr., ppm (IQR) | Median Δδ raw, ppm | Median rel. intensity (IQR) |
| --- | --- | --- | --- | --- | --- | --- | --- |
| Ficoll 400 | 50 | All | 85/86 | 0.99 | 0.003 (0.001–0.004) | 0.003 | 1.00 (0.92–1.06) |
| | | Flap 43–58 | 14/14 | 1.00 | 0.001 (0.001–0.004) | 0.001 | 1.07 (0.97–1.09) |
| | | Outside flap | 71/72 | 0.99 | 0.003 (0.001–0.005) | 0.003 | 0.99 (0.92–1.05) |
| | | Hydrophobic flap | 6/6 | 1.00 | 0.002 (0.001–0.003) | 0.002 | 1.04 (1.02–1.08) |
| | | Non-hydrophobic flap | 8/8 | 1.00 | 0.001 (0.001–0.004) | 0.001 | 1.09 (0.92–1.11) |
| Ficoll 400 | 100 | All | 86/86 | 1.00 | 0.003 (0.002–0.005) | 0.003 | 1.00 (0.90–1.14) |
| | | Flap 43–58 | 14/14 | 1.00 | 0.002 (0.002–0.004) | 0.002 | 1.11 (0.94–1.49) |
| | | Outside flap | 72/72 | 1.00 | 0.004 (0.002–0.005) | 0.004 | 0.98 (0.89–1.10) |
| | | Hydrophobic flap | 6/6 | 1.00 | 0.002 (0.001–0.003) | 0.002 | 1.12 (0.94–1.43) |
| | | Non-hydrophobic flap | 8/8 | 1.00 | 0.002 (0.002–0.004) | 0.002 | 1.11 (0.99–1.49) |
| Ficoll 400 | 150 | All | 80/86 | 0.93 | 0.005 (0.003–0.007) | 0.005 | 1.00 (0.87–1.17) |
| | | Flap 43–58 | 14/14 | 1.00 | 0.005 (0.004–0.007) | 0.006 | 1.14 (0.91–1.83) |
| | | Outside flap | 66/72 | 0.92 | 0.005 (0.003–0.007) | 0.005 | 0.98 (0.87–1.14) |
| | | Hydrophobic flap | 6/6 | 1.00 | 0.005 (0.004–0.010) | 0.005 | 1.20 (0.97–1.62) |
| | | Non-hydrophobic flap | 8/8 | 1.00 | 0.005 (0.004–0.007) | 0.006 | 1.10 (0.88–1.91) |
| Ficoll 400 | 200 | All | 48/86 | 0.56 | 0.006 (0.004–0.009) | 0.006 | 1.00 (0.86–1.30) |
| | | Flap 43–58 | 11/14 | 0.79 | 0.005 (0.004–0.006) | 0.006 | 1.29 (0.94–2.19) |
| | | Outside flap | 37/72 | 0.51 | 0.007 (0.004–0.010) | 0.007 | 1.00 (0.85–1.23) |
| | | Hydrophobic flap | 5/6 | 0.83 | 0.005 (0.005–0.006) | 0.005 | 1.29 (0.95–2.12) |
| | | Non-hydrophobic flap | 6/8 | 0.75 | 0.005 (0.004–0.007) | 0.006 | 1.50 (0.93–2.34) |
| Ficoll 400 | 250 | All | 12/86 | 0.14 | 0.008 (0.005–0.009) | 0.009 | 1.00 (0.80–1.26) |
| | | Flap 43–58 | 5/14 | 0.36 | 0.005 (0.005–0.006) | 0.006 | 1.51 (1.15–1.88) |
| | | Outside flap | 7/72 | 0.10 | 0.009 (0.008–0.010) | 0.009 | 0.80 (0.76–0.85) |

| Series | g/L | Group | Tracked (k/n) | Fraction | Median Δδ corr., ppm (IQR) | Median Δδ raw, ppm | Median rel. intensity (IQR) |
|---|---|---|---|---|---|---|---|
| | | Hydrophobic flap | 2/6 | 0.33 | 0.005 | 0.006 | 1.32 |
| | | Non-hydrophobic flap | 3/8 | 0.38 | 0.006 | 0.006 | 1.88 |
| Ficoll 400 | 300 | All | 4/86 | 0.05 | 0.010 (0.008–0.012) | 0.012 | 1.00 (0.95–1.28) |
| | | Flap 43–58 | 4/14 | 0.29 | 0.010 (0.008–0.012) | 0.012 | 1.00 (0.95–1.28) |
| | | Outside flap | 0/72 | 0.00 | — | — | — |
| | | Hydrophobic flap | 1/6 | 0.17 | 0.005 | 0.004 | 0.87 |
| | | Non-hydrophobic flap | 3/8 | 0.38 | 0.011 | 0.014 | 1.03 |
| PEG 8000 | 50 | All | 86/86 | 1.00 | 0.004 (0.002–0.006) | 0.005 | 1.00 (0.93–1.11) |
| | | Flap 43–58 | 14/14 | 1.00 | 0.006 (0.004–0.008) | 0.007 | 1.09 (0.99–1.26) |
| | | Outside flap | 72/72 | 1.00 | 0.003 (0.002–0.005) | 0.004 | 0.99 (0.92–1.07) |
| | | Hydrophobic flap | 6/6 | 1.00 | 0.006 (0.004–0.009) | 0.007 | 1.09 (1.01–1.22) |
| | | Non-hydrophobic flap | 8/8 | 1.00 | 0.006 (0.003–0.007) | 0.007 | 1.10 (0.97–1.26) |
| PEG 8000 | 100 | All | 81/86 | 0.94 | 0.006 (0.004–0.010) | 0.009 | 1.00 (0.86–1.17) |
| | | Flap 43–58 | 14/14 | 1.00 | 0.009 (0.005–0.017) | 0.014 | 1.11 (0.90–1.74) |
| | | Outside flap | 67/72 | 0.93 | 0.005 (0.004–0.010) | 0.008 | 0.99 (0.86–1.13) |
| | | Hydrophobic flap | 6/6 | 1.00 | 0.011 (0.007–0.017) | 0.014 | 1.09 (0.90–1.59) |
| | | Non-hydrophobic flap | 8/8 | 1.00 | 0.007 (0.004–0.013) | 0.013 | 1.11 (0.96–1.78) |
| PEG 8000 | 150 | All | 28/86 | 0.33 | 0.010 (0.006–0.017) | 0.016 | 1.00 (0.84–1.17) |
| | | Flap 43–58 | 7/14 | 0.50 | 0.010 (0.008–0.017) | 0.019 | 1.50 (1.25–1.65) |
| | | Outside flap | 21/72 | 0.29 | 0.010 (0.006–0.016) | 0.015 | 0.95 (0.79–1.07) |
| | | Hydrophobic flap | 3/6 | 0.50 | 0.010 | 0.019 | 1.48 |
| | | Non-hydrophobic flap | 4/8 | 0.50 | 0.013 (0.008–0.021) | 0.021 | 1.55 (1.24–1.77) |
| PEG 8000 | 200 | All | 10/86 | 0.12 | 0.013 (0.010–0.020) | 0.032 | 1.00 (0.81–1.21) |
| | | Flap 43–58 | 6/14 | 0.43 | 0.015 (0.008–0.024) | 0.033 | 1.07 (0.99–1.25) |
| | | Outside flap | 4/72 | 0.06 | 0.013 (0.011–0.016) | 0.025 | 0.85 (0.75–1.01) |
| | | Hydrophobic flap | 3/6 | 0.50 | 0.010 | 0.031 | 1.03 |
| | | Non-hydrophobic flap | 3/8 | 0.38 | 0.025 | 0.040 | 1.30 |
| PEG 8000 | 250 | All | 0/86 | 0.00 | — | — | — |
| | | Flap 43–58 | 0/14 | 0.00 | — | — | — |
| | | Outside flap | 0/72 | 0.00 | — | — | — |
| | | Hydrophobic flap | 0/6 | 0.00 | — | — | — |
| | | Non-hydrophobic flap | 0/8 | 0.00 | — | — | — |
| PEG 8000 | 300 | All | 0/86 | 0.00 | — | — | — |
| | | Flap 43–58 | 0/14 | 0.00 | — | — | — |
| | | Outside flap | 0/72 | 0.00 | — | — | — |
| | | Hydrophobic flap | 0/6 | 0.00 | — | — | — |
| | | Non-hydrophobic flap | 0/8 | 0.00 | — | — | — |
| Sucrose | 50 | All | 83/86 | 0.97 | 0.002 (0.001–0.004) | 0.004 | 1.00 (0.95–1.05) |
| | | Flap 43–58 | 14/14 | 1.00 | 0.003 (0.002–0.004) | 0.004 | 0.99 (0.94–1.04) |
| | | Outside flap | 69/72 | 0.96 | 0.002 (0.001–0.004) | 0.004 | 1.00 (0.95–1.05) |
| | | Hydrophobic flap | 6/6 | 1.00 | 0.003 (0.002–0.004) | 0.005 | 1.00 (0.95–1.04) |
| | | Non-hydrophobic flap | 8/8 | 1.00 | 0.003 (0.002–0.004) | 0.004 | 0.98 (0.94–1.03) |
| Sucrose | 100 | All | 86/86 | 1.00 | 0.003 (0.002–0.005) | 0.006 | 1.00 (0.94–1.10) |
| | | Flap 43–58 | 14/14 | 1.00 | 0.004 (0.003–0.006) | 0.007 | 1.05 (0.99–1.21) |
| | | Outside flap | 72/72 | 1.00 | 0.003 (0.002–0.004) | 0.005 | 0.99 (0.93–1.07) |
| | | Hydrophobic flap | 6/6 | 1.00 | 0.004 (0.004–0.006) | 0.008 | 1.05 (1.03–1.22) |
| | | Non-hydrophobic flap | 8/8 | 1.00 | 0.005 (0.002–0.006) | 0.006 | 1.06 (0.95–1.19) |
| Sucrose | 150 | All | 85/86 | 0.99 | 0.005 (0.003–0.007) | 0.008 | 1.00 (0.91–1.14) |
| | | Flap 43–58 | 14/14 | 1.00 | 0.007 (0.003–0.008) | 0.009 | 1.08 (0.95–1.37) |
| | | Outside flap | 71/72 | 0.99 | 0.004 (0.003–0.007) | 0.007 | 0.99 (0.91–1.09) |
| | | Hydrophobic flap | 6/6 | 1.00 | 0.006 (0.004–0.007) | 0.011 | 1.08 (1.00–1.32) |

| Series | g/L | Group | Tracked (k/n) | Fraction | Median Δδ corr., ppm (IQR) | Median Δδ raw, ppm | Median rel. intensity (IQR) |
|---|---|---|---|---|---|---|---|
| | | Non-hydrophobic flap | 8/8 | 1.00 | 0.008 (0.002–0.009) | 0.008 | 1.07 (0.84–1.34) |
| Sucrose | 200 | All | 85/86 | 0.99 | 0.007 (0.004–0.009) | 0.012 | 1.00 (0.92–1.22) |
| | | Flap 43–58 | 14/14 | 1.00 | 0.008 (0.004–0.010) | 0.012 | 1.14 (1.00–1.61) |
| | | Outside flap | 71/72 | 0.99 | 0.007 (0.004–0.008) | 0.012 | 0.99 (0.91–1.17) |
| | | Hydrophobic flap | 6/6 | 1.00 | 0.007 (0.004–0.009) | 0.014 | 1.16 (1.05–1.58) |
| | | Non-hydrophobic flap | 8/8 | 1.00 | 0.009 (0.001–0.012) | 0.011 | 1.13 (0.94–1.61) |
| Sucrose | 250 | All | 75/86 | 0.87 | 0.009 (0.005–0.012) | 0.016 | 1.00 (0.89–1.20) |
| | | Flap 43–58 | 13/14 | 0.93 | 0.009 (0.005–0.013) | 0.018 | 1.04 (0.94–1.71) |
| | | Outside flap | 62/72 | 0.86 | 0.009 (0.005–0.012) | 0.016 | 0.98 (0.87–1.15) |
| | | Hydrophobic flap | 6/6 | 1.00 | 0.009 (0.008–0.014) | 0.020 | 1.15 (0.96–1.61) |
| | | Non-hydrophobic flap | 7/8 | 0.88 | 0.011 (0.004–0.012) | 0.015 | 1.04 (0.97–1.68) |

Medians are over tracked features only. Δδ to 0.001 ppm and relative intensity to 0.01; IQR (25th–75th percentile) is shown where at least four features were tracked, and medians of fewer than four features are shown without a range. — indicates no tracked features in the group.

The flap region comprises 14 features (K45/I50 counted once). The hydrophobic flap subset comprises the six features with positive Kyte–Doolittle values (M46, I47, K45/I50, F53, I54, V56); the composite K45/I50 is assigned to it because it contains I50.

The median relative intensity of "All" tracked features is 1.00 by definition of the within-spectrum normalization.

Median Δδ values below about 0.003 ppm are at the measurement precision and do not by themselves indicate a perturbation.

**Table S7. Flap-versus-outside comparisons.** For each spectrum, tracked features in the flap region (residues 43–58) are compared with tracked features outside the flap. File: TableS7_cosolute_group_tests.csv.

| Series | g/L | Metric | Test | n flap[a] | n outside[a] | Flap[b] | Outside[b] | P[c] |
|---|---|---|---|---|---|---|---|---|
| Ficoll 400 | 50 | CSP (corrected) | Mann–Whitney | 14 | 71 | 0.001 | 0.003 | 0.17 |
| | | Relative intensity | Mann–Whitney | 14 | 71 | 1.07 | 0.99 | 0.090 |
| | | Tracked fraction | Fisher exact | 14/14 | 71/72 | 1.00 | 0.99 | 1.00 |
| Ficoll 400 | 100 | CSP (corrected) | Mann–Whitney | 14 | 72 | 0.002 | 0.004 | 0.074 |
| | | Relative intensity | Mann–Whitney | 14 | 72 | 1.11 | 0.98 | 0.059 |
| | | Tracked fraction | Fisher exact | 14/14 | 72/72 | 1.00 | 1.00 | 1.00 |
| Ficoll 400 | 150 | CSP (corrected) | Mann–Whitney | 14 | 66 | 0.005 | 0.005 | 0.73 |
| | | Relative intensity | Mann–Whitney | 14 | 66 | 1.14 | 0.98 | 0.060 |
| | | Tracked fraction | Fisher exact | 14/14 | 66/72 | 1.00 | 0.92 | 0.58 |
| Ficoll 400 | 200 | CSP (corrected) | Mann–Whitney | 11 | 37 | 0.005 | 0.007 | 0.11 |
| | | Relative intensity | Mann–Whitney | 11 | 37 | 1.29 | 1.00 | 0.050 |
| | | Tracked fraction | Fisher exact | 11/14 | 37/72 | 0.79 | 0.51 | 0.080 |
| Ficoll 400 | 250 | CSP (corrected) | Mann–Whitney | 5 | 7 | 0.005 | 0.009 | 0.20 |
| | | Relative intensity | Mann–Whitney | 5 | 7 | 1.51 | 0.80 | 0.010 |
| | | Tracked fraction | Fisher exact | 5/14 | 7/72 | 0.36 | 0.10 | 0.023 |
| Ficoll 400 | 300 | CSP (corrected) | Mann–Whitney | 4 | 0 | 0.010 | — | — |
| | | Relative intensity | Mann–Whitney | 4 | 0 | 1.00 | — | — |
| | | Tracked fraction | Fisher exact | 4/14 | 0/72 | 0.29 | 0.00 | <0.001 |
| PEG 8000 | 50 | CSP (corrected) | Mann–Whitney | 14 | 72 | 0.006 | 0.003 | 0.013 |
| | | Relative intensity | Mann–Whitney | 14 | 72 | 1.09 | 0.99 | 0.030 |
| | | Tracked fraction | Fisher exact | 14/14 | 72/72 | 1.00 | 1.00 | 1.00 |
| PEG 8000 | 100 | CSP (corrected) | Mann–Whitney | 14 | 67 | 0.009 | 0.005 | 0.049 |
| | | Relative intensity | Mann–Whitney | 14 | 67 | 1.11 | 0.99 | 0.10 |
| | | Tracked fraction | Fisher exact | 14/14 | 67/72 | 1.00 | 0.93 | 0.59 |
| PEG 8000 | 150 | CSP (corrected) | Mann–Whitney | 7 | 21 | 0.010 | 0.010 | 0.64 |
| | | Relative intensity | Mann–Whitney | 7 | 21 | 1.50 | 0.95 | 0.012 |
| | | Tracked fraction | Fisher exact | 7/14 | 21/72 | 0.50 | 0.29 | 0.21 |
| PEG 8000 | 200 | CSP (corrected) | Mann–Whitney | 6 | 4 | 0.015 | 0.013 | 0.91 |
| | | Relative intensity | Mann–Whitney | 6 | 4 | 1.07 | 0.85 | 0.26 |
| | | Tracked fraction | Fisher exact | 6/14 | 4/72 | 0.43 | 0.06 | <0.001 |
| PEG 8000 | 250 | CSP (corrected) | Mann–Whitney | 0 | 0 | — | — | — |

| Series | g/L | Metric | Test | n flap[a] | n outside[a] | Flap[b] | Outside[b] | P[c] |
|---|---|---|---|---|---|---|---|---|
| | | Relative intensity | Mann–Whitney | 0 | 0 | — | — | — |
| | | Tracked fraction | Fisher exact | 0/14 | 0/72 | 0.00 | 0.00 | 1.00 |
| PEG 8000 | 300 | CSP (corrected) | Mann–Whitney | 0 | 0 | — | — | — |
| | | Relative intensity | Mann–Whitney | 0 | 0 | — | — | — |
| | | Tracked fraction | Fisher exact | 0/14 | 0/72 | 0.00 | 0.00 | 1.00 |
| Sucrose | 50 | CSP (corrected) | Mann–Whitney | 14 | 69 | 0.003 | 0.002 | 0.30 |
| | | Relative intensity | Mann–Whitney | 14 | 69 | 0.99 | 1.00 | 0.78 |
| | | Tracked fraction | Fisher exact | 14/14 | 69/72 | 1.00 | 0.96 | 1.00 |
| Sucrose | 100 | CSP (corrected) | Mann–Whitney | 14 | 72 | 0.004 | 0.003 | 0.050 |
| | | Relative intensity | Mann–Whitney | 14 | 72 | 1.05 | 0.99 | 0.029 |
| | | Tracked fraction | Fisher exact | 14/14 | 72/72 | 1.00 | 1.00 | 1.00 |
| Sucrose | 150 | CSP (corrected) | Mann–Whitney | 14 | 71 | 0.007 | 0.004 | 0.12 |
| | | Relative intensity | Mann–Whitney | 14 | 71 | 1.08 | 0.99 | 0.16 |
| | | Tracked fraction | Fisher exact | 14/14 | 71/72 | 1.00 | 0.99 | 1.00 |
| Sucrose | 200 | CSP (corrected) | Mann–Whitney | 14 | 71 | 0.008 | 0.007 | 0.45 |
| | | Relative intensity | Mann–Whitney | 14 | 71 | 1.14 | 0.99 | 0.056 |
| | | Tracked fraction | Fisher exact | 14/14 | 71/72 | 1.00 | 0.99 | 1.00 |
| Sucrose | 250 | CSP (corrected) | Mann–Whitney | 13 | 62 | 0.009 | 0.009 | 0.55 |
| | | Relative intensity | Mann–Whitney | 13 | 62 | 1.04 | 0.98 | 0.081 |
| | | Tracked fraction | Fisher exact | 13/14 | 62/72 | 0.93 | 0.86 | 0.68 |

[a] For CSP and relative intensity, the number of tracked features entering the test. For tracked fraction, tracked/total features in each region.

[b] Group medians ($\Delta\delta$ in ppm to 0.001; relative intensity to 0.01) or tracked fractions (to 0.01).

[c] Two-sided Mann–Whitney U test (CSP, relative intensity) or two-sided Fisher's exact test on the $2 \times 2$ table of tracked and untracked features (tracked fraction). P values to two significant figures, or $P < 0.001$. Tests are descriptive and are not corrected for multiple comparisons (51 tests). — indicates that the test is undefined because one group has no tracked features (Ficoll 400 at 300 g/L; PEG 8000 at 250 and 300 g/L).

**Table S8A. Solvent accessibility at cantilever and dimer-interface positions**

Paired values below preserve the saved note’s chain A/B ordering.

| *Coordinate set* | *Position 71 side chain* $Å^2$ | *Position 97 side chain*$Å^2$ | *Position 70 side chain* $Å^2$ | *Position 72 side chain* $Å^2$ | *Backbone N(71)* $Å^2$ | *Backbone N(97)* $Å^2$ |
|---|---|---|---|---|---|---|
| *5T84* | 5 / 16 | 0 / 0 | 150 / 175 | 100 / 95 | 0.0 / 0.1 | 0 / 0 |
| *3IXO* | 4 / 5 | 0 / 0 | 133 / 141 | 82 / 99 | 0.0 / 0.1 | 0 / 0 |
| *1HHP* | 3 | 0 | 136 | 89 | 0.0 | 0 |
| *2R8N* | 4 | 0 | 134 | 87 | 0.0 | 0 |
| *3U71* | 3 | 0 | 136 | 91 | 0.0 | 0 |
| *4NPU* | 8 / 6 | 0 | 124 / 145 | 100 / 94 | 0.1 / 0.7 | 0 |
| *5B18* | 19 / 15 | 0 / 6 | 176 / 123 | 111 / 81 | 0.2 / 0.0 | 0 |
| *5T2E* | 16 | 1 | 169 | 69 | 0.0 | 0 |
| *3UF3* | 24 | 0 / 1 | 169 / 168 | 93 / 91 | 0.2 / 0.1 | 0 |
| *1TW7* | 22 / 21 | 0 | 171 | 104 | 0.3 / 0.2 | 0 |
| *MD c/t* | 3 / 6 | 0 | 124 / 147 | 87 / 94 | 0.0 / 0.3 | 0 |
| *MD wide-open* | 2 / 11 | 4 / 4 | 143 / 146 | 92 / 89 | 0.0 / 0.8 | 0 |

Side-chain and backbone-nitrogen SASA are reported separately and without hydrophobicity weighting. Paired entries denote chains A/B as recorded in the analysis note. Side-chain areas are rounded to whole $Å^2$; zero therefore denotes a rounded value rather than necessarily exact zero. MD entries represent individual coordinate snapshots, not trajectory-averaged quantities.

**Table S8B. Local Cα displacement relative to 1HHP**

| Model | Position 71 (Å) | Flap comparator (Å) | Verification status |
| --- | --- | --- | --- |
| 1HHP | 0 (reference) | 0 (reference) | By definition |
| 5T84 | 0.7 | 3.8 | Manuscript-reported; regenerate and verify flap selection |
| MDWO | 1.6 | 6.8 | Manuscript-reported; regenerate and verify flap selection |

Non-reference values above are transcribed from the manuscript, not newly verified numerical outputs. Add chain-resolved displacements and position-97 displacement after regeneration.

#### S4. Reproducibility and file inventory

**Structural analysis** (values regenerated 10 September 2026):

- TableS1_structures_and_measurements.csv — summary measurements including the fixed-weight control column
- TableS2_per_residue_SASA.csv — per-residue, per-chain SASA and weights, all sixteen flap-tip positions, all eight structures
- TableS3_KD_weights.csv — weight assignment for the 43–58 window
- Cleaned coordinate files for all eight structures (figure-source/structures/; the crystallographic entries are Git-LFS objects)
- flaptip_sasa.py, measure_all7.py — calculation scripts
- Software: FreeSASA 2.2.1 (Python bindings), NumPy, Python 3; figures in PyMOL

**HSQC analysis** (values regenerated 29 September–5 October 2026):

- analysis/hsqc_matrix_pipeline/pipeline.py → out/per_residue_all_spectra.csv — all tracking, raw and offset-corrected CSPs, and relative intensities
- out/spectrum_info.csv — acquisition metadata per spectrum
- source-data/acd-matrices/ — the ACD 2DNMR ASCII processed matrices (18 unbound + 4 IDV spectra)
- figure-source/cosolute-csp/ — prep.py, render_maps.py, fig_peg.py, fig4_assemble.py, figS_series.py, make_SI_tables.py, CAPTIONS.md, and SOP_rebuild_cosolute_figures.md (the step-by-step rebuild procedure, including environment setup and validation checks)

6) Blackburn, M. E. Ph.D. Dissertation, University of Florida, Gainesville, FL, 2010.

7) Huang, X.; De Vera, I. M. S.; Veloro, A. M.; Blackburn, M. E.; Kear, J. L.; Carter, J. D.; Rocca, J. R.; Simmerling, C.; Dunn, B. M.; Fanucci, G. E. Inhibitor-Induced Conformational Shifts and Ligand-Exchange Dynamics for HIV-1 Protease Measured by Pulsed EPR and NMR Spectroscopy. *J. Phys. Chem. B* **2012**, 116, 14235–14244.

8) Huang, X.; De Vera, I. M. S.; Veloro, A. M.; Rocca, J. R.; Simmerling, C.; Dunn, B. M.; Fanucci, G. E. Backbone $^{1}H$, $^{13}C$, and $^{15}N$ Chemical Shift Assignment for HIV-1 Protease Subtypes and Multi-Drug Resistant Variant MDR 769. *Biomol. NMR Assign.* **2013**, 7, 199–202.
